# Multi-evidence Framework for Variant-to-Function Mapping at Lipid Trait GWAS Loci

**DOI:** 10.64898/2026.12.07.772039

**Authors:** Quang Vinh Phan, Jonathan D Rosen, Hufeng Zhou, Eric van Buren, Tian Yu, Jing Zhao, Justin Delano, Jayoung Ryu, Naadia Rashid, Estelle Lecluze, Karthik Guruvayurappan, Xihong Lin, Kushal Dey, Michael I Love, Luca Pinello, Karen Mohlke, Guillaume Lettre, Richard Sherwood

## Abstract

Elevated low-density lipoprotein cholesterol (LDL-C) is a causal, heritable and treatable driver of cardiovascular disease, and early genetic diagnosis can change outcomes. Most inherited risk lies in common, largely non-coding variation at hundreds of lipid loci, where linkage disequilibrium obscures which variant acts and through what mechanism. While functional assays promise to resolve this, single assays may not uncover causal variants with confidence and to what extent the different assays agree with each other. In this study we built a library of common variants at 18 cholesterol loci, each harbouring a gene with a validated hepatic LDL-C uptake phenotype, and tested variants in hepatocyte-like cells on their effect on a cellular phenotype by base editing and CRISPR interference with an LDL-C uptake readout, and their impact on chromatin accessibility by varACCESS and transcriptional activity by massively parallel reporter assay (MPRA). Each assay recovered the expected cholesterol biology, yet the variants they nominated scarcely overlapped, emphasizing each functional assay’s strengths and limitations in capturing different steps of the variant-to-function path. Requiring both that a variant’s surrounding element is needed for LDL-C uptake and that its two alleles differ in activity, we shortlisted the hundreds of linked variants to a ranked candidate list. Computational annotations predicted hits and effect direction for assays measuring the same molecular quantity, but no annotation predicted base-editing hits or the direction of effect on LDL-C uptake. One candidate, rs17248748 in *LDLR* intron 1, strengthens a predicted HNF4A binding site and raised LDL-C uptake when installed in its native context, in line with the lower serum LDL-C of carriers.

## Introduction

Blood levels of low-density lipoprotein cholesterol (LDL-C) are a major, causal risk factor for cardiovascular diseases (CVDs)^1^, which are among the leading causes of death and disability worldwide^2^. Family-based studies estimate that about 50% of the variation in LDL-C is heritable^3^, and polygenic risk scores (PRS) are increasingly used to capture this cumulative genetic burden by summarizing the effects of thousands of common, small-effect variants into a single metric^4^. These common variants are identified by large-scale genome-wide association studies (GWAS). The most recent GWAS of blood lipids, a multi-ancestry meta-analysis of about 1.65 million individuals by the Global Lipids Genetics Consortium, identified more than 900 loci associated with LDL-C, high-density lipoprotein cholesterol (HDL-C), triglycerides and total cholesterol^4^. Many of these loci lie near genes in which rare variants cause monogenic dyslipidemia or carry a gene-level rare-variant burden for altered lipid levels, such as LDLR, APOB and PCSK9^5^.

For most of these loci, however, the causal variants remain unknown because of linkage disequilibrium (LD), and the molecular mechanisms by which they change serum cholesterol are poorly understood. Most GWAS signals lie in non-coding regions, which suggests that many causal variants act by altering gene regulation^6,7^. Several approaches help narrow the candidates. Statistical fine-mapping assigns each variant a posterior probability of being causal, but fine-mapping of large multi-cohort meta-analyses often produces false-positive credible sets, because the constituent cohorts differ in sample size per single-nucleotide polymorphism (SNP), genotyping array, imputation panel and ancestry^8^. At individual loci, colocalization of GWAS signals with expression or chromatin accessibility quantitative trait loci (eQTL, caQTL) in the liver points to variants that affect both the trait and a molecular phenotype^6^. However, many trait-associated GWAS loci fail to colocalize with baseline QTLs, reflecting both systematic differences in the types of regulatory variants discovered by GWAS versus standard QTL mapping and the limits of steady-state expression assays^9,10^. Annotation of chromatin features, such as open chromatin and histone modifications, marks the cis-regulatory elements (CREs) where transcription factors (TFs) bind and where variants could disrupt TF binding^7,11^. Sequence-based deep-learning models now predict variant effects on chromatin accessibility and gene expression directly from DNA sequence^12,13^. While these approaches are useful for ranking variants, none of them shows consistently high discrimination of causal variants, and none probes whether a variant changes a cellular phenotype relevant to disease.

Advances in functional genomics now allow variant effects to be measured at scale. Partitioned heritability analyses using stratified LD score regression (S-LDSC) show that variants associated with LDL-C and related lipid traits are strongly enriched in liver-specific regulatory elements and liver-expressed genes^14,15^, which makes hepatocytes the appropriate cell type in which to measure their effects. Massively parallel reporter assays (MPRAs) test thousands of short sequences for allele-specific transcriptional activity, but outside their native chromatin context^16,17^. Allele-specific chromatin accessibility assays measure whether a variant alters the openness of its surrounding chromatin^18,19^. While these assays measure molecular activity rather than a cellular phenotype, CRISPR screens are able to perturb the endogenous locus and read out a phenotype. Because the liver clears most circulating LDL through the LDL receptor^20,21^, flow cytometric measurement of fluorescent LDL uptake by hepatoma cells such as HepG2 is a practical cellular proxy for one component of the control of serum LDL-C^22–24^. Genome-wide CRISPR knockout screens with this readout, combined with rare-variant association in the UK Biobank, identified genes whose disruption alters both LDL uptake and serum LDL-C^23^. At the level of individual variants, CRISPR interference (CRISPRi) induces local heterochromatin over a span of roughly hundreds of base pairs to a few kilobases (typically ∼1–2 kb) around the guide, silencing the targeted regulatory element^25^. It therefore assesses whether the genetic element containing a variant exerts transcriptional regulatory function, but not which variant within that element is responsible. Base editors install single-nucleotide changes at the endogenous locus and so test the variant itself^26,27^. Base-editing screens with an LDL-uptake readout have been used to classify coding variants in LDLR and to identify common regulatory variants that alter LDL uptake^22^.

Each of these approaches captures one layer of variant function, all have distinct bias and noise profiles, and a single assay is rarely enough to establish that a non-coding variant is causal. For example, MPRAs can miss effects that depend on native chromatin, and element-level CRISPRi cannot resolve individual variants. That reporter assays, chromatin annotations, and CRISPR screens return heterogeneous and complementary answers is recognized^25^, and several studies have combined them at individual loci, where an allele-specific reporter or accessibility signal nominates a variant and a CRISPR perturbation then confirms that the element or its target gene responds^6,28–30^. Used in this way the assays form a validation funnel, which reports the variants on which they agreed and not the denominator, so how often they agree or disagree has not been measured. It is therefore not known how often these assays agree on the same variants, or how their results compare and combine with statistical and computational evidence. Here we addressed these questions at 18 lipid loci, each selected because its candidate gene alters LDL-C uptake in HepG2 CRISPR-knockout screening and carries gene-level rare-variant burden or established monogenic evidence for an effect on lipid levels^5,23^. From these loci we selected 2,493 candidate variants on human genetic evidence alone, with no use of functional annotation, and tested them in the liver cell line HepG2 with three library-wide assays: adenine base editing and CRISPRi with an LDL-C uptake readout, and varACCESS. A further 207 variants, chosen from the results of those assays, were followed up by MPRA. Base editing, CRISPRi and varACCESS each reproduced their intended assay phenotype against independent benchmarks, yet they rarely converged on the same variant. Computational and chromatin annotations predicted hits where the annotation and the assay report the same molecular quantity, whereas no annotation predicted base-editing hits. We therefore nominated candidates by requiring both element-level and allele-level support from at least two assays, which identified 162 variants at 17 loci. We followed up on one of them, rs17248748 in *LDLR* intron 1, where installing the alternate allele with a cytosine base editor raised LDL-C uptake 1.20-fold. The allele strengthens a predicted HNF4A binding site and lies in a cis-regulatory element whose silencing lowers LDL-C uptake, consistent with a gain of enhancer function and with the lower serum LDL-C of carriers.

## Results

### Selection of 18 cholesterol loci and a variant set for functional testing

To define a variant set for functional testing, we chose GWAS-significant loci surrounding genes which enable cell-intrinsic LDL-C uptake screening. We started from 923 genomic loci associated with all five lipid traits combined (LDL-C, HDL-C, non-HDL-C, total cholesterol and triglycerides) in a trans-ancestry GWAS meta-analysis from the Global Lipids Genetics Consortium^4^ (Fig. 1A). Candidate effector genes at these loci were taken from the genes named in that study and in the Million Veteran Program GWAS^31^. We kept loci whose named gene gave significant phenotypes in HepG2 fluorescent LDL-C uptake CRISPR-KO screening and which show significant gene-level rare-variant burden or are known monogenic dyslipidemia drivers^5,23,32^. Eighteen loci passed this filter, containing 24 gene hits.

**Figure 1.**
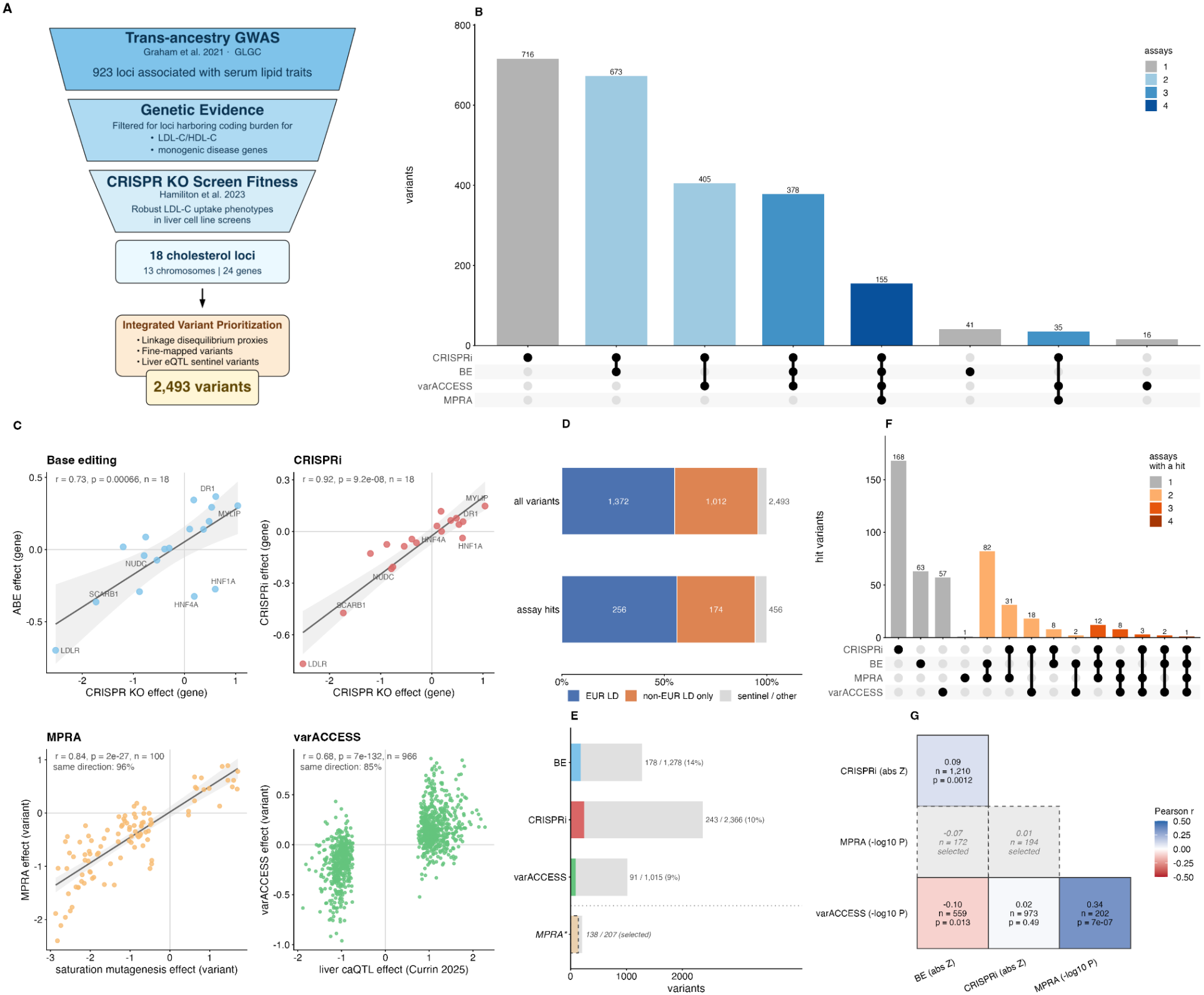
A four-assay functional screen of 2,493 variants at 18 cholesterol loci. **(A)** Locus and variant selection. Loci associated with serum lipid traits in the Global Lipids Genetics Consortium trans-ancestry GWAS (Graham et al. 2021) were filtered on genetic evidence and on LDL-C uptake phenotypes in gene-targeted CRISPR knockout screens in HepG2 cells, giving 18 cholesterol loci on 13 chromosomes containing 24 candidate effector genes. Within ±500 kb of each gene, GWAS and GTEx liver eQTL sentinel variants were expanded to trans-ancestry linkage-disequilibrium proxies and supplemented with statistically fine-mapped variants, giving 2,493 unique variants. Functional annotation was not used in selection. **(B)** Combinations of assays in which each variant was tested (UpSet). Bars are coloured by the number of assays and the connected dots below give the combination; the eight largest combinations are shown. **(C)** The assays reproduce known effects. Base editing (ABE) and CRISPRi: gene-level effect of the positive-control gRNAs on LDL-C uptake against the same gene’s effect in the gene-targeted CRISPR knockout screen (n = 18 genes; the ABE gene score is the median mu over its guides), and for MPRA, 100 *LDLR*-promoter variants previously measured by saturation mutagenesis (Kircher et al., 2019; r = 0.84, 96% same direction). varACCESS: variant-level effects against liver caQTL effects (Currin et al. 2025; n = 966, 85% agreeing in direction). **(D)** What the non-European linkage disequilibrium added. Variants are classed, by the r² ≥ 0.8 LD lists, as in LD with a European sentinel (EUR LD), in LD with an East Asian, South Asian or African sentinel but no European one (non-EUR LD only), or in neither list (sentinels themselves and eQTL leads). The top bar is all 2,493 variants and the bottom bar the 456 assay hits. **(E)** Hits per assay. Coloured bars are variants called significant and grey bars the remainder of those tested, with counts and hit rates at the right. MPRA is drawn below the rule and marked with an asterisk because the tested set selected from hits in the other assays. **(F)** Which assays called the same variant (UpSet) among the 456 variants that are a hit in at least one assay, coloured by the number of assays with a hit. MPRA is drawn alongside the others, but because library was selected from hits elsewhere the test of whether the assays agree more often than chance uses only the three library-wide assays: of 533 variants tested by BE, CRISPRi and varACCESS, 47 were hit in two or more against 55 expected if the assays scored independently (P = 0.29, exact binomial). **(G)** Pairwise Pearson correlations between the assays’ signal strength (|BE Z|, |CRISPRi Z|, MPRA −log₁₀P, varACCESS −log₁₀P), each pair computed on the variants tested in both. The BE–MPRA and CRISPRi–MPRA cells are greyed, dashed and italic and carry no p value, because library tested only variants already selected for being hits in the assay on the other axis, which restricts the range and pushes r toward zero. The MPRA–varACCESS cell is drawn normally, since varACCESS took no part in that selection.

Variants were selected on human genetic evidence alone, with no use of functional annotation. In a 1-Mb window (±500 kb) around each gene we identified 178 sentinel variants, comprising GLGC GWAS sentinels and GTEx liver eQTL sentinels. We expanded these to their trans-ancestry linkage-disequilibrium proxies and complemented the set with statistically fine-mapped variants, giving 2,493 unique candidate variants. Loci differed widely in size and variant count, ranging from 12 variants at the *HNF4A* locus to 365 across the 1,839-kb *LDLR*/*SMARCA4* locus, and in genomic span from 24 kb (*NHLRC2*) to 2,096 kb (*ABCA1*) (Supplementary Fig. S1).

We tested candidate variants with four functional assays in the liver cell line HepG2: (1) activity-normalized base editing (BE) screening installed selected variants and measured their impact on cellular LDL-C uptake^22^; (2) CRISPRi screening epigenetically silenced the genomic region surrounding each variant and tested for changes in LDL-C uptake; (3) a massively parallel reporter assay (MPRA) assessed variants and their surrounding sequence for allele-specific transcriptional regulatory function; and (4) varACCESS tested selected variants for their ability to modulate chromatin accessibility. CRISPRi covered nearly every variant (2,366/2,493; 94.9%). BE was limited to variants with at least one A or T allele in the HepG2 genome^33^ (1,278; 51.3%), and varACCESS was tested on a subset (1,015; 40.7%). MPRA covers 207 variants (8.3%) and were chosen from the results of the other three assays, so 157 of the 207 (75.8%) are base-editing hits, 68 (32.9%) CRISPRi hits and 13 (6.3%) varACCESS hits. Each assay used benchmarked positive and negative controls (described below). Almost all variants (2,450; 98.3%) were tested by at least one assay, and most by more than one: 1,093 (43.8%) by two assays, 429 (17.2%) by three and 155 (6.2%) by all four (Fig. 1B). Because the MPRA was done with follow-up of our own hits, the four-assay intersection is likewise a set of our hits, where 141 of the 155 (91.0%) are base-editing hits.

### Functional assays recover known gene-level cholesterol biology

We first asked whether each assay reproduced known biology (Fig. 1C). In the BE screen we included gRNAs that ablate splice donor and acceptor sequences in each of the 24 candidate genes as positive controls, and safe-site and non-targeting gRNAs as negative controls^34^. Gene-level effect sizes of these controls correlated with those in our previous gene-targeted CRISPR-KO screen (r = 0.73, P = 6.6 × 10⁻⁴, n = 18 genes). In CRISPRi we targeted the promoter regions of the 24 genes as positive controls, with safe-site negative controls, and found a stronger correlation with the CRISPR-KO results (r = 0.92, P = 9.2 × 10⁻⁸). In both assays *LDLR* showed the largest reduction in uptake, matching its knockout phenotype, and *MYLIP*, a negative regulator of LDLR, the largest increase.

To verify that the MPRA reports allelic effects on regulatory activity, we included 100 single-nucleotide variants across the *LDLR* promoter (chr19:11,089,298–11,089,474) whose effects had been measured independently by saturation mutagenesis (Kircher et al., 2019). The MPRA closely reproduced these reference effects (Pearson r = 0.84, P = 2 × 10⁻²⁷; Spearman ρ = 0.80; Figure 1C), and 96 of the 100 variants changed activity in the same direction in both datasets. Ninety-one variants reached significance in the MPRA (adjusted P < 0.05).

The varACCESS library included reference and alternate alleles for reported liver caQTL variants and for variants with no detected association as a null set^35^. Across 966 caQTL variant pairs, measured allelic editing differences correlated with the reported liver caQTL effects (r = 0.68) and agreed in direction for 84.9% of pairs.

Overall, these correlations indicate that each screen captured its intended assay phenotype.

### Hit rates of functional assays and their concordance

Significant variants were defined by statistical enrichment over assay-specific negative controls. Across the three library-wide assays, hit rates were modest and similar (Fig. 1E): BE 178/1,278 (13.9%), CRISPRi 243/2,366 (10.3%) and varACCESS 91/1,015 (9.0%), and MPRA, 138/207 variants (66.7%). Effect sizes and significance for every tested variant are shown per assay in supplementary Fig. S2.

Counting all four assays together, 456 variants were called by at least one assay and 289 (63.4%) by one assay only. Effect magnitudes were correspondingly uncorrelated between those three, with all pairwise Pearson correlations |r| ≤ 0.11 (Fig. 1F). MPRA signal strength does correlate with varACCESS (r = 0.34, P = 6.6 × 10⁻⁷, n = 202) and not with the two uptake assays (|r| ≤ 0.07), which is the same pattern as the direction benchmark above and is not explained by the selection, since the selection was on BE and CRISPRi.

### Trans-ancestry linkage disequilibrium contributed a third of the hits

Because sentinels were expanded using trans-ancestry LD, we asked what non-European LD added (Fig. 1D). Of the 2,493 variants, 1,372 (55.0%) are in LD with a sentinel in Europeans, while 1,012 (40.6%) entered the library only through LD in a non-European population, and 109 (4.4%) are sentinels themselves or were added by fine-mapping. Among the 456 variants with an assay hit, 174 (38.2%) came from non-European LD alone. Variant selection restricted to European LD would therefore have missed about a third of the functional signals we detected.

### Computational annotations predict chromatin accessibility changes and open chromatin status

We next asked how well computational predictions and chromatin annotations agree with the measured effects. Eight annotations were assembled for the screened variants (Fig. 2A), grouped by what they predict: allele-specific accessibility (AlphaGenome HepG2 and liver DNase, n = 2,476 each; ChromBPNet HepG2, n = 2,210), allele-specific transcription (AlphaGenome CAGE at the site, n = 2,493; AlphaGenome RNA for the causal gene, n = 2,407), active chromatin at the site irrespective of allele (HepG2 ATAC ±250 bp and H3K27ac ±500 bp, n = 2,493 each), and trait association (GLGC LDL-C, n = 2,337). Odds ratios are per standard deviation of the annotation, from binomial models with locus fixed effects, among variants tested in that assay. Agreement was assay-specific (Fig. 2B) with varACCESS hits were the best predicted by every accessibility model. AlphaGenome HepG2 DNase (OR 1.65 per SD, P = 6.6 × 10⁻⁵), AlphaGenome liver DNase (1.61, P = 1.5 × 10⁻⁴), ChromBPNet HepG2 (1.59, P = 2.2 × 10⁻⁴), and AlphaGenome CAGE (1.35, P = 0.018). CRISPRi hits were predicted by the element-level annotations HepG2 ATAC (1.22, P = 0.004) and H3K27ac (1.21, P = 0.006), which is consistent with CRISPRi silencing an active element rather than testing an allele. CRISPRi hits were also predicted by expression of the causal gene (AlphaGenome RNA, 1.16, P = 0.036). No annotation predicted MPRA hits (odds ratios 0.97–1.27, all P > 0.12, n = 185–204) or BE hits (all P > 0.05).

**Figure 2.**
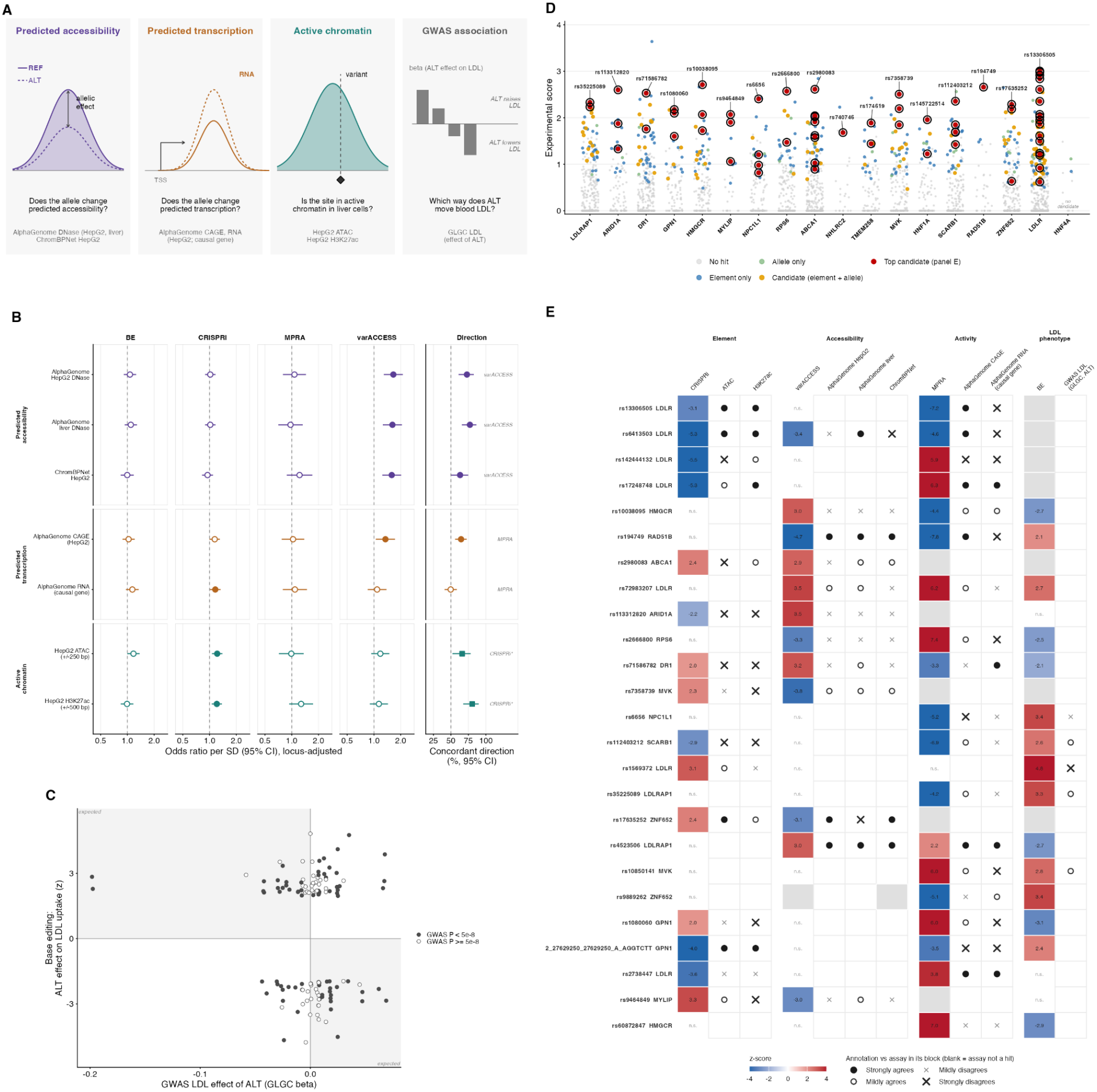
Computational annotations agree with the assays and nomination of candidate variants. **(A)** The computational annotations used in this figure, grouped by what they measure: predicted accessibility (AlphaGenome DNase in HepG2 and liver, ChromBPNet HepG2), predicted transcription (AlphaGenome CAGE at the site and RNA of the causal gene), active chromatin in liver cells (HepG2 ATAC and H3K27ac) and GWAS association (GLGC LDL effect of the ALT allele). **(B)** Annotation agreement with the assays. The first four columns give odds ratios per standard deviation, with 95% confidence intervals, from a binomial GLM of hit status in that assay on the annotation with locus fixed effects, among the variants tested in that assay; filled points mark P < 0.05. Annotations enter as within-locus rank-normal z. The right-hand column gives the share of hits whose direction the annotation predicts correctly, with 95% confidence intervals, against the assay named beside each point (chance = 50%); for the element annotations the comparison is signal strength at a CRISPRi hit rather than a direction, marked with an asterisk. **(C)** GWAS effect agreement with the base-editing direction. For BE hits at variants whose ALT allele the ABE screen could install, the effect of ALT on LDL-C uptake against the GLGC LDL effect of ALT. Shaded quadrants are those expected if lowering hepatocyte LDL uptake raises blood LDL, and filled points are variants with GWAS P < 5 × 10⁻⁸. **(D)** Experimental score of every screened variant, by locus, in chromosome order. The score is the within-locus rank-normal z of each assay’s signal strength (|BE Z|, |CRISPRi Z|, MPRA −log₁₀P, varACCESS −log₁₀P), clipped at zero and combined by Stouffer’s method over the assays that tested the variant. Points are coloured when element evidence is a CRISPRi hit, allele evidence is an MPRA, varACCESS or a BE hit, and a candidate has both from two or more assays. Candidates are ranked within linkage group. **(E)** The 25 highest-scoring of the 63 linkage-group leaders. Assay cells give the signed z from the data sheet, coloured where the assay called a hit (n.s. = tested but not significant; blank = not tested). Each block pairs an assay with the annotations that predict the same thing, and each annotation cell shows how it agrees with that assay: filled and open circles are strong and mild agreement, bold and thin crosses strong and mild disagreement, and a blank means the paired assay was not a hit.

We then tested for directional agreement of each annotation that is scored against the assay it is paired with (Fig. 2B, right). Among varACCESS hits, the AlphaGenome DNase models recovered the measured allelic direction in 72.9% of cases (HepG2, n = 70, P = 1.7 × 10⁻⁴) and 77.1% (liver, n = 70, P = 6.0 × 10⁻⁶), with ChromBPNet at 63.1% (n = 65, P = 0.046). AlphaGenome CAGE recovered the measured allelic direction at 64.5% of MPRA hits (n = 138, P = 8.4 × 10⁻⁴), while AlphaGenome RNA for the causal gene was not able to detect a clear transcriptional shift between the reference and alternate allele (49.6%, n = 135). Direction is therefore predicted where the model and the assay report the same molecular quantity, here the allelic accessibility, or transcription initiation at the site.

The two element-level annotations, HepG2 ATAC and H3K27ac, have no allelic direction, so scoring was based on how often CRISPRi silencing moved LDL-C uptake in the same direction as loss of the causal gene among CRISPRi hits in the top quartile of the mark. HepG2 ATAC agreed in 66.1% of cases (n = 56, P = 0.022) and H3K27ac in 80.4% (n = 56, P = 5.0 × 10⁻⁶), so where a CRISPRi hit sits in strong active chromatin site, the sign of its effect usually matches the gene’s expected direction.

For base-editing hits, we compared the measured change in LDL-C uptake with the GWAS effect of the same allele (Fig. 2C). An allele that raises blood LDL-C should lower hepatocyte LDL-C uptake, however there was no directional agreement with only 51% of 127 hits fell in the expected quadrants (Spearman ρ = −0.04, P = 0.64), and restricting to genome-wide significant variants (74 of 127) did not improve this as well.

### Experimental scoring nominates candidate variants

Because each assay answers a different question, we set out to select candidate variants based on their agreement at both the element level and the allelic level, as measured by our assays. A variant had element-level support if it was a hit in CRISPRi (the surrounding element is required for LDL-C uptake), and allele-level support if it was a hit in MPRA, in varACCESS, or in BE (the two alleles differ in activity). We defined a candidate with both kinds of support from at least two assays and thereby shortlisted 162 of the 2,450 tested variants (6.6%) (Fig. 2D) and ranked these based on their experimental score calculated by Stouffer’s method. Candidates were found at 17 of the 18 loci, with none at *HNF4A*, the smallest locus (Supplementary Fig. S3).

A 1-Mb locus usually carries several independent association signals, so one top candidate per locus reports only the strongest and masks the rest. For example, the *LDLR*/*SMARCA4* locus is 1.8 Mb and holds 365 variants, which would be a large loss of potential top candidates if we would select per locus only. We therefore grouped the 2,493 variants by linkage: two variants belong to the same group if they tag a common GWAS sentinel at r² ≥ 0.8 in any of the four ancestries (EU, SAS, EAS, AFR), or are linked through a chain of such variants. This gave 221 groups: 128 hold a single variant, the largest holds 206, and only one spans more than one locus. The shortlisted 162 candidates fall in 63 of these groups. Fig. 2D circles the leading candidate of each and labels the strongest at each locus; Fig. 2E shows the 25 highest-scoring of the 63 with their annotations (all 63 shown in Supplementary Fig. S4). At *LDLR*/*SMARCA4* the 365 screened variants fall into 38 linkage groups, 16 of which carry a candidate. The four highest-scoring candidates are all at *LDLR*/*SMARCA4* and all lead different linkage groups: rs13306505 (experimental score 3.01, the highest in the study), rs6413503 (2.98), rs142444132 (2.92) and rs17248748 (2.84). The strongest elsewhere are rs10038095 at *HMGCR* (2.71) and rs194749 at *RAD51B* (2.66). Rs17248748 ranks fourth at its locus but is the leading candidate of its own linkage group of 17 variants. The annotation columns beside each candidate agree only in part, indicating that annotations should be treated as an indication for functional mechanism rather than as a filter for top candidates.

### An HNF4A-site variant in LDLR intron 1 raises LDLR activity

To test whether this evidence identifies variants with a coherent mechanism, we followed up one leading candidate (Fig. 3). rs17248748 (chr19:11,095,364 hg38, C>T) is a GWAS sentinel for both candidate genes at its locus, *LDLR* and *SMARCA4* (β = −0.074, SE 0.0055, alternate-allele frequency 1.8%, n = 1,356,780). The variant lies in *LDLR* intron 1, 5.9 kb downstream of the transcription start site, within an ENCODE distal enhancer-like cCRE (Fig. 3A).

**Figure 3.**
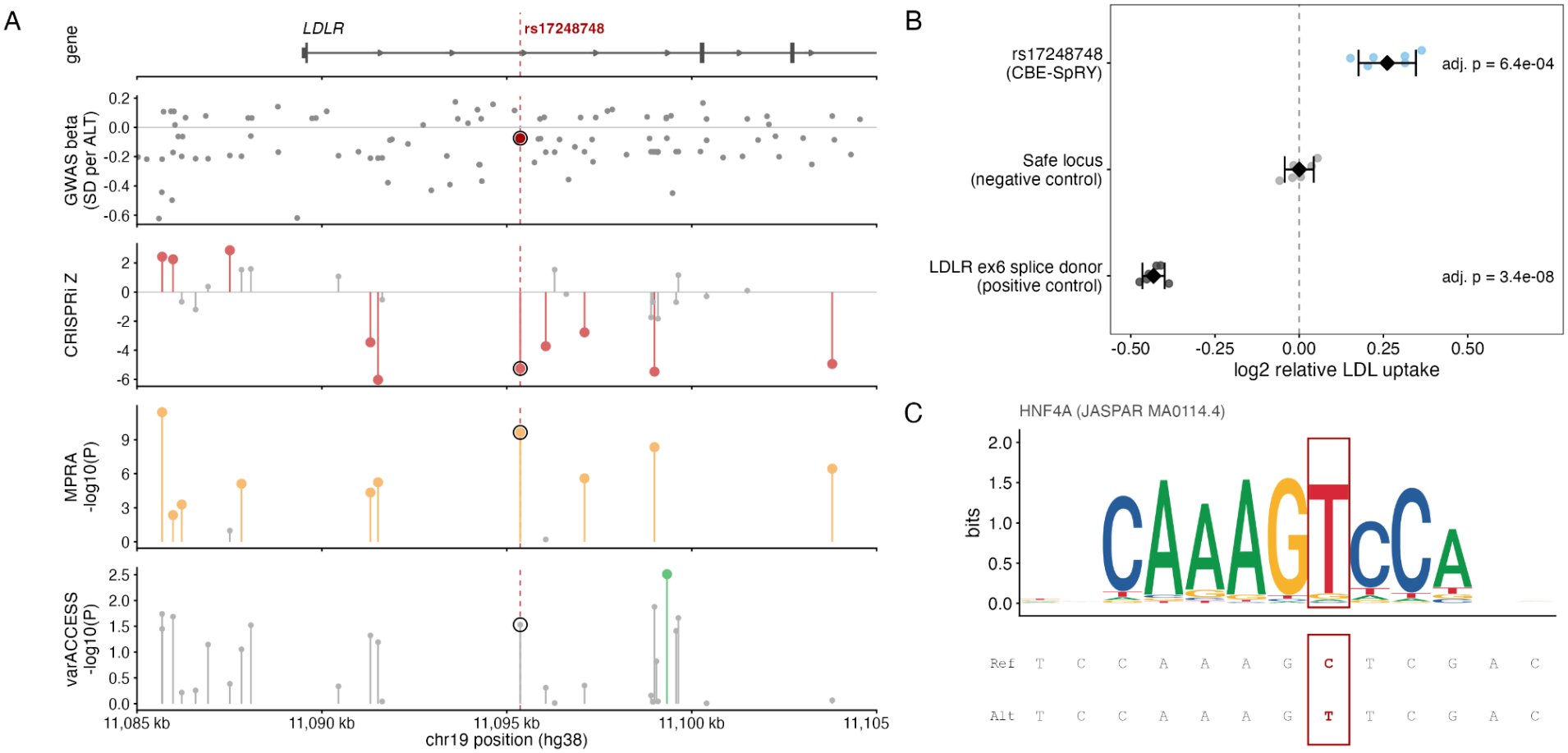
rs17248748 at LDLR is a candidate causal variant that raises LDL-C uptake when installed. **(A)** The *LDLR* promoter and first intron (chr19:11,085,000–11,105,000, hg38). Tracks from the top: the *LDLR* gene model; the GLGC multi-ancestry LDL effect of ALT in SD units, with a 95% confidence interval on rs17248748; CRISPRi Z; MPRA −log₁₀(P); and varACCESS −log₁₀(P). In the assay tracks, coloured lollipops are hits and grey lollipops are variants tested without a hit. The dashed line, label and rings mark rs17248748. **(B)** Arrayed base editing of rs17248748 tested by pHrodo-LDL uptake flow cytometry, against a safe-locus negative control and an *LDLR* exon 6 splice-donor positive control. Points are wells (6 per sample, technical replicates of one nucleofected pool), and diamonds with bars are the mean and 95% confidence interval on the log₂ scale. P values are Welch t tests against the negative control, Benjamini–Hochberg adjusted across the 8 comparisons on the plate. **(C)** rs17248748 strengthens an HNF4A motif. Top: information-content logo of HNF4A (JASPAR MA0114.4, 13 bp), aligned to its best plus-strand match containing the variant. Bottom: the reference and alternate sequence over that window, with the variant column boxed. motifbreakR scores rise from 8.1 (REF, P = 2 × 10⁻³) to 9.4 (ALT, P = 9 × 10⁻⁵).

CRISPRi repression of the surrounding element reduced LDL-C uptake (Z = −5.26), identifying an element required for *LDLR* activity, and MPRA found the alternate allele to increase reporter activity (log₂ fold-change +0.52, adj.P = 3.3 × 10⁻⁹). varACCESS did not call this variant (alternate minus reference editing +0.007, P = 0.029, q = 0.10), and the initial pooled base-editing screen could not test this variant, as ABE8e installs A·T to G·C changes and a C>T substitution is outside its capability.

We therefore installed the variant with a cytosine base editor, where the edited cell pool reached 7.93% C>T conversion at the variant site (Supplementary Fig. S5). Installing the ALT allele of rs17248748 with CBE-SpRY increased LDL uptake in HepG2 by 20% (1.20-fold, 95% CI 1.13–1.27, adj. *P* = 6.4 × 10⁻⁴), while CRISPRi silencing of the same element reduced it. Both are consistent with the GWAS effect of the ALT allele on serum LDL-C (β = −0.074, *P* = 1.1 × 10⁻⁴³), where an allele raises hepatocyte LDL uptake would lower circulating LDL-C, likely through increased *LDLR* activity.

AlphaGenome places the alternate allele in the top 1% of the locus for predicted HepG2 accessibility (ATAC log₂FC +0.46, hepatocyte DNase +0.23, liver ATAC +0.23) and likewise in the top 1% for predicted transcription, with the effect on CAGE (+0.23) much larger than on steady-state *LDLR* RNA (+0.047), both near the largest values at the locus (Supplementary Fig. S6).

A predicted transcription-factor mechanism fits the increase of LDLR activity (Fig. 3D). Of 1,092 position weight matrices scanned, four were affected by the variant, representing three factors, and every one was strengthened by the alternate allele: HNF4G (JASPAR MA0484.2, 8.22 → 9.61), HNF4A by both of its matrices (JASPAR MA0114.4, 8.10 → 9.43, allelic *P* 1.6 × 10⁻³ → 9.4 × 10⁻⁵; HOCOMOCO H11MO.0.A, 9.32 → 10.11) and, more weakly, ZFP82 (9.11 → 9.78). HNF4A and HNF4G are the principal hepatocyte nuclear receptors, and *LDLR* is among the genes whose hepatic expression depends on them, so a gained HNF4 site is the mechanism one would predict for an allele that raises *LDLR*-dependent uptake.

### The screening data are browsable within IGVF Lipids Knowledge Portal

To make these results accessible beyond this manuscript, the data are deposited in the IGVF Lipids Knowledge Portal (https://lipidkp.genohub.org), where variant-level results from all four assays sit alongside the regulatory and variant-to-gene evidence a reader would otherwise assemble by hand (Fig. 4A). The portal holds GWAS fine-mapped credible sets, a HepG2 MPRA of roughly 393,000 variants from UNC and ENCODE [CONFIRM count], ENCODE candidate cis-regulatory elements, single-cell enhancer-to-gene (scE2G) links in seven liver cell types, liver cV2F functional scores, liver ChromHMM states, and Open Targets locus-to-gene (L2G) and PGBoost predictions, stored as a variant–element–gene graph on hg38 and served through a genome browser, gene pages and variant pages, with a public API and CSV export.

**Figure 4.**
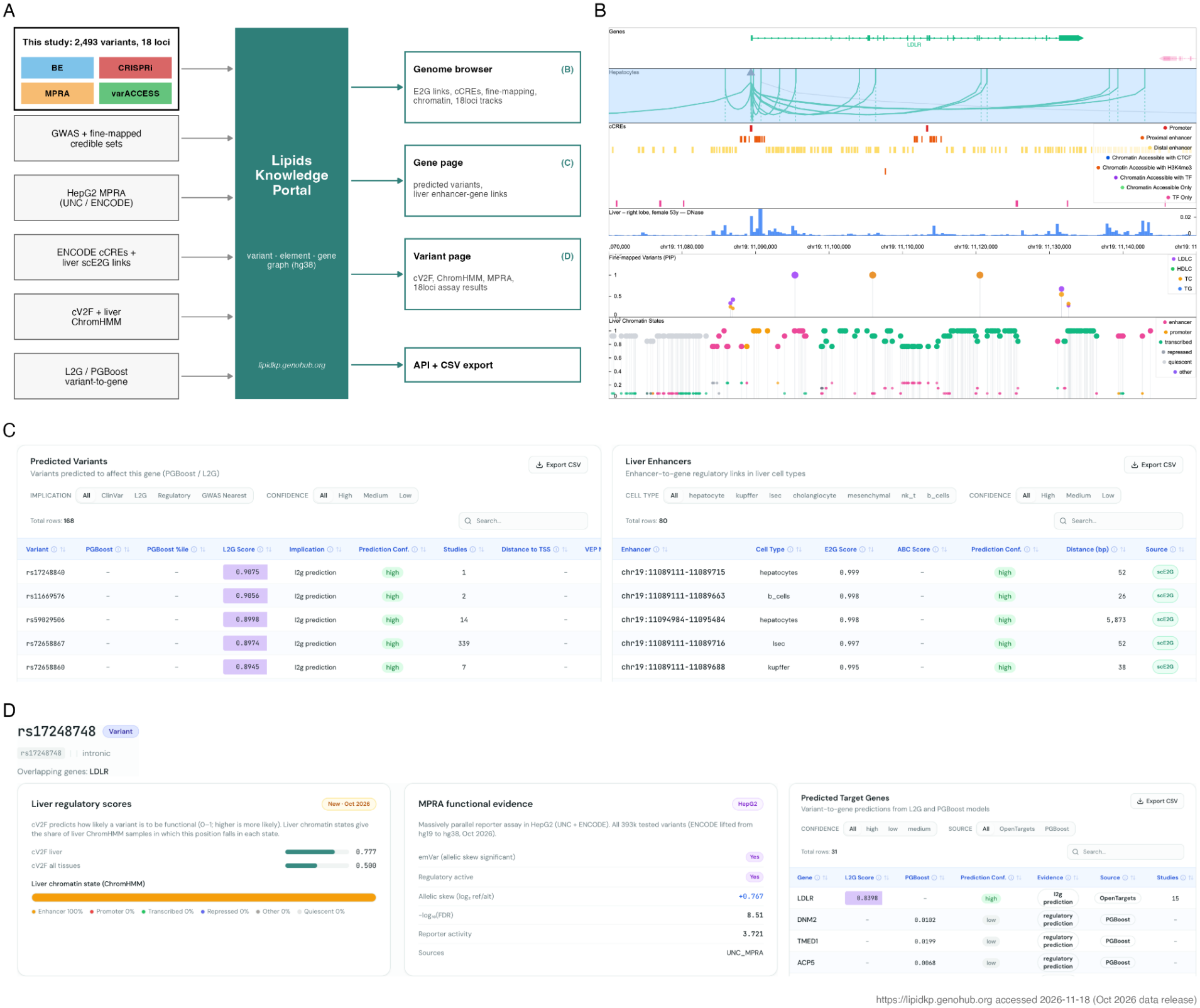
The screen data in the Lipids Knowledge Portal. **(A)** How the portal assembles its evidence. This study’s BE, CRISPRi, MPRA and varACCESS results join GWAS and fine-mapped credible sets, HepG2 MPRA (UNC and ENCODE), ENCODE cCREs with liver scE2G links, cV2F with liver ChromHMM, and L2G/PGBoost variant-to-gene predictions in a variant–element–gene graph on hg38, which is served through the genome browser (B), gene pages (C), variant pages (D) and an API with CSV export. **(B)** The portal’s genome browser at the *LDLR* locus, showing the gene model, liver scE2G enhancer–gene links in hepatocytes, ENCODE cCREs coloured by class, liver DNase signal, fine-mapped variants by PIP and trait, and liver chromatin states. **(C)** The *LDLR* gene page: variants predicted to act on *LDLR* by L2G and PGBoost, and liver enhancer-to-gene links by cell type, both filterable and exportable. **(D)** The rs17248748 variant page: liver regulatory scores (cV2F and liver ChromHMM state), the HepG2 MPRA evidence (emVar, allelic skew and reporter activity), and the predicted target genes from L2G and PGBoost. Portal accessed 2026-11-18 at https://lipidkp.genohub.org (October 2026 data release).

The *LDLR* window shows what this adds (Fig. 4B). Our assay tracks appear next to hepatocyte enhancer-to-gene links, cCREs classed by type, liver DNase signal, fine-mapped variants plotted by posterior inclusion probability and coloured by lipid trait, and the per-state frequency of liver ChromHMM calls, so a variant that scores in one of our screens can be placed in its regulatory context and attributed to a gene on one page. The *LDLR* gene page collects the same evidence from the gene’s side (Fig. 4C): 168 variants with predicted action on *LDLR*, ranked by L2G score, and 80 scE2G enhancer-to-gene links, of which 17 are in hepatocytes. The strongest hepatocyte links are the promoter itself (E2G score 0.999, 52 bp from the transcription start site) and an element 5.9 kb downstream at chr19:11,094,984–11,095,484 (0.998).

That second element contains rs17248748, and its variant page assembles the external evidence for it (Fig. 4D): a liver cV2F score of 0.777, an enhancer ChromHMM state in 100% of liver samples, emVar status in the portal’s HepG2 MPRA (log₂ allelic skew +0.767, −log₁₀FDR = 8.51), and *LDLR* as its top L2G prediction (0.84, high confidence). The hepatocyte scE2G link and the cV2F and ChromHMM annotations are independent of this study and corroborate the assignment of the variant to *LDLR*.

## Discussion

We measured the function of 2,493 candidate variants at 18 cholesterol-associated GWAS loci with four assays in HepG2 cells, and compared the measurements with eight computational annotations and with the GWAS association itself. Two assays read out an endogenous cellular phenotype, LDL-C uptake after adenine base editing or CRISPR interference; two read out the regulatory activity of the variant sequence, by massively parallel reporter assay and by allele-specific chromatin accessibility. Each assay recovered the expected cholesterol biology at the gene or element level, yet among the three library-wide assays the variants they nominated barely overlapped. Computational annotations predicted hits and direction in the assay that report the same molecular quantity but none predicted base-editing hits. Requiring that a candidate variant must be a hit in our genetic element and allelic effect assays at the same time, we nominated 162 candidates at 17 loci, and one of them, rs17248748 in *LDLR* intron 1, reproduced as an LDLR-activating variant in a LDL uptake assay.

Each assay reproduced known gene-level biology within its own dataset, yet the signals did not correlate between the assays (Fig. 1C, G). The more careful reading is that the assays interrogate different steps in the path from sequence to phenotype. MPRA tests a short sequence for autonomous transcriptional activity outside its native chromatin. It can therefore detect an allelic effect on a motif whose element is dispensable in HepG2, and it can miss effects that depend on native chromatin context or on distance-dependent enhancer–promoter contact. Likewise, varACCESS installs each allele in a lentiviral vector context and reports allele-specific chromatin accessibility, however, it does not establish that an accessibility change propagates to causal gene expression or to LDL-C uptake. CRISPRi silences the element containing the variant rather than the variant itself, and thereby reports on an element-level rather than on an allele-level. Furthermore, CRISPRi targeting variants within the gene-body can show coding-strand bias and interfere with transcription elongation, creating a false-positive that mimics enhancer silencing even when the variant has no true regulatory role^36^. Base editing changes the nucleotide in its native context and is the closest proxy for the genetic effect, but it is constrained by the modest effect sizes expected for individual non-coding variants.

Prior pooled CRISPRi established element-to-gene mapping. Tiling more than 1 Mb around *MYC* and *GATA1* in K562 cells identified nine distal enhancers whose silencing changed both expression and proliferation^37^ and CRISPRi-FlowFISH tested over 3,500 candidate element–gene connections for 30 genes and produced the activity-by-contact model^38^. Across 254,974 single-cell transcriptomes, the crisprQTL design fo Gasperini et al. perturbed 5,920 candidate enhancers and scored 470 of them with high-confidence (hit rate 7.9%), which is comparable with the achieved hit rate of 10% in our CRISPRi screening^25^. However, none of these studies could attribute an effect to an allele and Base editing supplied the allelic resolution that CRISPRi lacks. STING-seq paired CRISPRa and CRISPRi of 91 noncoding blood-trait loci with single-cell transcriptomic and proteomic readouts to assign 124 cis target genes, and then used precise variant insertion by base editing to connect individual variants to those expression changes^29^. Massively parallel base editing in primary human haematopoietic stem and progenitor cells carried the approach into primary cells and across differentiation states, identified non-coding variants modulating fetal haemoglobin, and had to add pooled single-cell genotyping to characterise editing outcomes, as a guide actually installs varies from cell to cell^39^. The closest comparator to our own base-editing approach was a base editing screen conducted by Ryu et al., where missense effects are large enough to align with carrier phenotypes in the UK Biobank, while the common regulatory variants the screen pinpointed remained the harder, smaller-effect class^22^. What no prior study has done is run allele-level and element-level perturbation alongside a MPRA and an accessibility assay on one prespecified variant set and ask how often they agree. The sequential, funnel-shaped designs above report the agreements they find but never the number of chances to agree, which is addressed in this study.

Agreement between the computational annotations and our measurements was strong and it tracked what each annotation was trained on. The three accessibility models predicted varACCESS hits and recovered the direction of the varACCESS allelic effect. The element-level chromatin marks, HepG2 ATAC and H3K27ac, predicted CRISPRi hits and AlphaGenome CAGE recovered the direction of the MPRA allelic effect. However, despite being the assay closest to the genetic effect, base editing did not agree with any annotation, either in hit status nor in direction. At the same time, the direction of effect on LDL-C uptake in our base-editing screen showed no directional concordance with the GWAS effect. Here, two factors likely contribute to the low agreement: First, effect sizes on both sides are small, making the direction the least robust quantity that either the functional assay or the GWAS effect produces. Second, hepatic LDL clearance is one of several routes by which a locus can change serum LDL-C. A variant acting mainly through hepatic apoB-particle secretion, through intravascular lipoprotein remodeling and HDL metabolism, or through intestinal cholesterol absorption need not move LDL-C uptake in HepG2 in the expected direction, or at all.

In polygenic risk scores, the distinction between a causal variant and the variants that merely tag it has direct practical consequences. Since such scores traditionally assign weights to tagging variants rather than to causal ones, tagging relationships differ between populations even when the underlying causal variant does not. Scores derived predominantly from European cohorts therefore transfer poorly to individuals of other ancestries and their deployment would distribute the benefit of genomic prediction unequally across ancestries^40^. Methods that aim to estimate causal rather than tagging effects can recover part of this gap by shifting weight toward the variants that are more likely to be causal^41^. Our data do not address these methods directly, but they do speak to the variant-level evidence on which such methods depend on. Of note, the ancestry composition of our library allows a coverage-matched comparison. Of the 2,493 variants tested, 1,012 (40.6%) entered the library only through linkage disequilibrium with a sentinel variant in a non-European population. Among the 533 variants tested by all three library-wide assays, the proportion of variants meeting our element plus allele candidate rule was comparable for variants in European LD and for variants reachable only through non-European LD (7.7% and 6.3%). The probability of functional support therefore appears largely independent of whether a variant would have been accessible to a European-only study. Thus, the limited portability of current scores may stem less from a lack of signal in non-European LD blocks than from the fact that these blocks are interrogated less frequently.

What our data do suggest is that assay-measured, allele-level evidence is the appropriate input for causal-effect PRS methods, since such evidence is not concentrated in European LD blocks, and that no single assay or annotation is sufficient on its own to nominate a candidate variant with confidence. Scaling this comparison across loci, assays and cell types, in the form in which the IGVF catalogue now distributes it^42,43^, is what would be necessary before experimental variant effects could inform a polygenic score.

## Methods

### Base editing screening

Base editing library was cloned into CRISPRv2FE-ABE8e-SpRY-BsrGI (Addgene #213008). Library was amplified using NEBNext Ultra II Q5 Master Mix, cloned using NEBuilder HiFi DNA Assembly Master Mix and electroporated into Endura competent cells (Biosearch Technologies) for propagation. Lentivirus was produced in HEK293T cells (ATCC CRL-3216) using TransIT-Lenti transfection reagent, titered and incubated with 6.25×10^6 ABE8e-SpRY stable HepG2 cells per replicate at a multiplicity of infection of 0.3 to 0.5. Four biological replicates were performed. After 24 hours, medium containing lentivirus was removed, and fresh DMEM medium with 2 mM valproic acid (VPA) was added to promote base editing. After another 24 hours of treatment with medium and VPA, medium with 500 ng/ml puromycin was added and cells underwent selection for the next 5 to 7 days and were split as needed.

After complete selection as defined by complete death of concurrent untransduced HepG2 control, cells were started on the 2 day LDL uptake protocol: On day 0, library cells were split, counted and replated onto 15-cm plates at 1×10^5 cells per cm^2. On the evening of day 1, DMEM medium was removed and replaced with Opti-MEM to induce overnight serum starvation. On the morning of day 2, medium was replaced with Opti-MEM supplied with 2.5 ug/ml BODIPY FL LDL (Thermo Fischer Scientific) and incubated for 4-6 hours. After this incubation period, cells were trypsinized, stained with 50 ng/ml DAPI and sorted based on BODIPY FL LDL fluorescence levels into four bins (top 20%, top 20-40%, bottom 20%, and bottom 20-40%). gDNA was isolated from cells of each sorted bin as well as from an unsorted bulk population and prepared for NGS.

### CRISPRi screening

An HepG2 cell line was constructed for high-efficiency lentiviral CRISPRi screening. First, a clonal HepG2 TASOR knockout line was generated as follows. Nucleofection mix was prepared by mixing 300 pmol TASOR sgRNA (synthesized by IDT as Alt-R CRISPR-Cas9 sgRNA; Spacer sequence 5’-CTCGTGGCTGAGGCTCTGGG-3’) with 100 pmol of SpCas9 (IDT Alt-R CRISPR-Cas9), 1.4 ul of 30% (v/v) glycerol, 16.4 ul Nucleofection solution and 3.6 ul supplement solution (SF Cell Line 4D-Nucleofector X Kit), and incubated for 15 minutes at room temperature. 400,000 trypsinized HepG2 cells were spun down at 300xg for 5 minutes, resuspended in nucleofection mix and pulsed in the Lonza Amaxa 4D-Nucleofector system with the EN-100 nucleofection program. Cells were recovered in DMEM medium and kept in culture for 2 weeks until subcloning via limited dilution. Clones were verified for frameshift mutation in TASOR via PCR/Sanger sequencing and one clone was selected for further experiments. HepG2 TASOR KO cells were then transduced with lentivirus derived from pLenti-dCas9-ZNF563KRAB-P2A-BFP-HygroR and subsequently flow cytometrically sorted to enrich for cells with high BFP signal.

CRISPRi library was cloned into pLenti-gRNAFE-Puro-PPT. Library was amplified using NEBNext Ultra II Q5 Master Mix, cloned using NEBuilder HiFi DNA Assembly Master Mix and electroporated into Endura competent cells (Biosearch Technologies) for propagation. Lentivirus was produced in HEK293T cells (ATCC CRL-3216) for each library using TransIT-Lenti transfection reagent, titered and incubated with 6.25×10^6 dCas9-ZNF563KRAB stable HepG2 TASOR KO cells per replicate at a multiplicity of infection of 0.3 to 0.5. Four biological replicates were performed. After 24 hours, medium containing lentivirus was removed, and fresh DMEM medium was added. After another 24 hours, medium with 500 ng/ml puromycin was added and cells underwent selection for the next 5 to 7 days and were split as needed. LDL-C uptake screen was performed as stated in the Base editing screening section.

**Base Editing and CRISPRi Library Preparation and Next-Generation Sequencing** gDNA collection from each population was used as input for a PCR1 reaction aimed at amplifying the integrated construct spanning the gRNA as well as adding different inline PE1 barcodes to specific samples for downstream analysis. The ideal total gDNA input per sample for PCR1 was 20 ug DNA, but if less than 20 ug gDNA was collected, then total gDNA yield was input into PCR1. NEBNext Ultra II Q5 Master Mix was used for amplification. Following PCR1, reactions were individually PCR purified using a standard QIAquick PCR purification kit. Next, qPCR2 was performed from 0.5 ul of each purified sample in a 15 ul qPCR reaction to determine the optimal number of cycles for PCR2. PCR2 cycle counts were chosen to be two to three cycles less than the qPCR2 Ct for the corresponding sample, with the minimum number of PCR2 cycles being five. To set up PCR2, half of each sample’s purified PCR1 product was then used with NEBNext Ultra II Q5 Master Mix. After PCR2, samples were PCR purified again and were then run on a 2200 Agilent TapeStation to quantify the product. Samples were then pooled based on their molarity, and the pool was purified to remove unwanted products using SPRIselect beads (Beckman Coulter). After bead purification, the pooled sample was sequenced using the Element AVITI sequencer with paired-end sequencing and >50 nucleotides for read 1 and >36 nucleotides for read 2.

### MPRA screening library design and cloning

Each tested variant was represented by oligonucleotides carrying the reference and the alternate allele within a 200 bp genomic context, synthesised as a pool and cloned upstream of a minimal promoter and a luciferase reporter in the IGVF MPRA vector, with each allele linked to multiple random barcodes downstream of the reporter.

HepG2 cells were cultured on collagen type I (Sigma-Aldrich C3867) coated dishes in MEM α (Gibco 12561) supplemented with 10% FBS (Gibco A52567-01) and 1 mM sodium pyruvate (Gibco 11360-070). Cells were dissociated with trypsin-EDTA (Sigma-Aldrich T3924), pelleted, washed with PBS (Corning 21-031-CV), counted and resuspended at 5 × 10⁶ cells per 100 µl in cold Neon NxT Resuspension R buffer (Thermo Fisher N10096K). Plasmid MPRA library was added at 16.7 µg per 5 × 10⁶ cells and the suspension kept on ice. Each 100 µl suspension was electroporated with the Neon NxT 100-µl kit at 1,400 V, 20 ms, 2 pulses; electroporations for a replicate were pooled, rested for at least 15 min at room temperature, and seeded onto collagen-coated 15-cm dishes in pre-warmed MEM α with 20% FBS (to aid recovery) and 1 mM sodium pyruvate, at 300 µl of electroporated cells per dish.

48 hours after electroporation cells were lysed in RLT Plus buffer (Qiagen RNeasy) supplemented with 2-mercaptoethanol (Sigma-Aldrich M3148; 10 µl per 1 ml RLT Plus), using 2.4 ml lysis buffer per 15-cm dish, collected by scraping, and stored at −80 °C until extraction.

Lysates were homogenised for 20 s with a rotor-stator homogeniser and RNA extracted with the Qiagen RNeasy kit using four spin columns per 15-cm dish, including the optional on-column DNase digest (Qiagen RNase-Free DNase Set, 79254) between the two RW1 washes. Columns from one dish were eluted in 30 µl RNase-free water each and combined. RNA was quantified on a NanoDrop, treated with the TURBO DNA-free kit (Invitrogen) using 50 µg RNA in 50 µl, re-quantified with the Qubit RNA assay (Thermo Fisher Q32852), and 50 µg per sample taken forward with 1 µl murine RNase inhibitor (NEB M0314S).

Reporter transcripts were reverse transcribed with a reporter-specific primer (IGVF_Lib_Han_RT) so that only barcode-containing mRNA was captured. Per replicate, 50 µl RNA, 6.25 µl 10 mM dNTPs and 15.75 µl 2 µM IGVF_Lib_Han_RT (250 nM final) were annealed at 65 °C for 5 min and 50 °C for 3 min, chilled on ice, split across four tubes, and reverse transcribed with SuperScript III (Invitrogen 18080044) at 47 °C for 80 min followed by 85 °C for 5 min. Residual RNA was removed with an RNase A/T1 and RNase H cocktail (Invitrogen AM2286 and EN0202) at 37 °C for 30 min. Replicate tubes were pooled, cleaned with 2× AmpPure SPRI beads (Beckman Coulter A63880) and eluted in 30 µl water. A no-reverse-transcriptase control was carried through in parallel.

cDNA was amplified with Q5 Hot Start High-Fidelity 2× Master Mix (NEB M0494L) and the adapter primers IGVF_Lib_Hand and IGVF_Lib_Seq_Luc_R (1 µM each) in the presence of 0.5× SYBR Green I (Invitrogen S7563), split across eight 25 µl qPCR wells with a no-template control, cycled at 98 °C 10 s, 63 °C 15 s, 72 °C 30 s for 15–22 cycles, and removed from the cycler as amplification began, so that no reaction was taken into plateau. Products were cleaned with 1× SPRI beads and eluted in 30 µl water.

The input plasmid DNA library was processed in parallel to give the DNA (input) arm of the assay. Plasmid was diluted to 1 ng/µl and 22 µl amplified with the same primer pair at 500 nM for 10–15 monitored cycles, cleaned with 1× SPRI beads, digested with DpnI (NEB R0176S; 30 µl sample, 37 °C for 30 min) to remove residual bacterially methylated template, and purified with the Zymo Clean & Concentrator-5 kit (D4013).

Each cDNA and DNA sample was then indexed in a six-cycle PCR (98 °C 10 s, 67 °C 30 s, 72 °C 60 s) with Q5 HF 2× Master Mix, 600 nM P5_Seq_Luc_F and 600 nM of a sample-unique P7 index primer, which adds the P5 and P7 flowcell sequences and the sample index around the barcode. Reactions were pooled, cleaned with 1× SPRI beads, eluted in 20 µl, and checked on an Agilent TapeStation D1000 Screen Tape and/or a 6% TBE PAGE gel for the expected ∼281 bp product. Libraries were quantified by Qubit, pooled at a DNA:RNA ratio of 1:3 to 10 nM in 100 µl, and sequenced with custom read-1 and index sequencing primers.

Barcode reads were assigned to oligos, counted per sample, and allelic effects estimated as the log₂ ratio of RNA to DNA barcode counts for the alternate relative to the reference allele, with p-values and Benjamini-Hochberg q-values computed per variant across replicates. Variants with several oligo windows were summarised to one effect per variant. As an external benchmark, allelic effects were compared with the saturation-mutagenesis MPRA of Kircher et al. 2019 across the 97 variants shared between the two datasets.

### varACCESS screening

varACCESS measures chromatin accessibility of a short sequence integrated at a fixed genomic site, allele by allele, by treating nuclei with the double-stranded DNA cytosine deaminase DddA and reading the resulting substitutions by amplicon sequencing. DddA deaminates the cytosine of a TC dinucleotide, which reads on the opposite strand as a G-to-A change within a GA dinucleotide; accessible DNA is edited more. Because the reference and alternate constructs of a variant sit at the same locus in the same cell population, the difference in editing between them is an allele-specific accessibility effect, measured within one population rather than across donors as in caQTL mapping.

Each library member was synthesised as a 230-nt oligonucleotide: a constant 20-nt 5′ handle, a 9-nt barcode, a 181-nt insert carrying the variant with 90 nt of genomic context on each side, and a constant 20-nt 3′ handle. The two handles contain no TC or GA dinucleotide and therefore carry no editable position, so all measured editing falls within the designed insert.

Of the 2,493 variants screened in this study, 1,053 were included in the varACCESS library as reference and alternate inserts (2,104 oligonucleotides), and 1,015 were tested, the remainder failing the depth or replicate requirements below. These oligonucleotides were part of a larger 7,499-member library that also carried the assay’s benchmark panels: 1,050 published liver caQTL variants and 1,050 matched non-caQTL variants as reference/alternate pairs, 300 housekeeping-promoter positive controls, 300 genomic safe-site negative controls, a promoter mutation series, and an *LDLR* promoter variant set.

The library was cloned into the varACCESS lentiviral entry vector pLenti Safe3 entry NeoR, which places the barcoded insert between the two handles, flanked in turn by approximately 500 nt of human genomic sequence with no annotated function across 127 cell lines, buffering the insert from the accessibility of the integration site. The vector was linearised with BamHI-HF, the library amplified out of synthesis with Q5 Hot Start High-Fidelity 2× Master Mix under qPCR-monitored cycling so that amplification stopped within the log-linear phase, and the two fragments assembled with NEBuilder HiFi at a threefold molar excess of insert. The assembly was electroporated into Endura electrocompetent cells across four electroporations and maxiprepped, giving more than 100-fold coverage of the 7,499 members.

Lentivirus was produced in HEK293FT cells with pMDLg/pRRE, pRSV-Rev and pVSV-G, pooled from supernatant collected at approximately 24, 48 and 72 h, filtered, concentrated with Lenti-X Concentrator and titrated on HepG2 TASOR-knockout cells by G418 resistance. Four biological replicates were transduced independently, each a separate 15-cm plate of 6.25 × 10⁶ cells with polybrene at 8 µg/ml, at the virus dose giving approximately MOI=0.5 infection efficiency so that few cells received more than one integration. Selection in 500 µg/ml G418 began 48 h after transduction and continued for at least five days and two splits, until a no-virus control plate was completely dead. Two plasmid-library samples were carried through amplicon preparation and sequencing without deaminase treatment and provide the pre-treatment substitution background.

Nuclei from 1 × 10⁷ cells per replicate were released in ice-cold ATAC lysis buffer (10 mM Tris-HCl pH 7.5, 10 mM NaCl, 3 mM MgCl₂, 0.1% IGEPAL CA-630, 0.01% digitonin, 0.1% Tween-20) for 3 min on ice and pelleted. Each pellet was resuspended in a 500-µl reaction of 1× ATAC-seq buffer (10 mM Tris-HCl pH 7.5, 5 mM MgCl₂, 10% dimethylformamide), 0.01% digitonin, 0.1% Tween-20, uracil glycosylase inhibitor (NEB M0281) and 0.5 µM purified DddA, and incubated at 37 °C for 60 min with gentle mixing; the inhibitor preserves the deamination product as uracil until amplification. DNA was purified immediately (Zymo Genomic DNA Clean & Concentrator-25).

Up to 20 µg of deaminated genomic DNA per replicate was amplified across the barcoded insert with uracil-tolerant Q5U Hot Start 2× Master Mix (NEB M0597) for 18 cycles, using equimolar mixes of staggered forward and reverse primers carrying 2–6 random nucleotides to provide base diversity. Products were indexed in a second PCR with NEBNext Multiplex i5/i7 primers for a cycle number set by a parallel EvaGreen qPCR, pooled on the molarity of the ∼375-nt band, cleaned with 0.8× SPRI beads, and sequenced on an Illumina NextSeq with read 1 of at least 150 nt, read 2 of up to 150 nt and 8-nt dual indices. Treated and untreated samples were pooled separately.

Paired reads were trimmed of the 5′ primer footprint with cutadapt, pairs lacking it discarded, and mates merged with FLASH (minimum overlap 10 nt, maximum 130 nt, mismatch ratio 0.25). Merged reads were matched against the 190-nt designed sequences (9-nt barcode plus 181-nt insert) by prefix lookup and fixed-position anchors; reads resolving to none or to more than one design were discarded. Reads of the expected length were accepted with at most three mismatches outside TC and GA contexts, and reads within 6 nt of that length were realigned allowing one contiguous gap. For each insert, replicate and editable position, the editing fraction is the number of assigned reads carrying the expected substitution over the depth at that position. Only cytosines preceded by thymine and guanines followed by adenine within the insert were scored, and positions below depth 20 were excluded. The four treated replicates carried 5.5–6.5 million assigned reads each.

A fixed positional mask, applied through the 5-mer centred on each edited base, excluded sites whose immediate sequence context differs between the two constructs of a pair: insert positions 1 and 2 in every oligonucleotide, because their 5-mer reaches into the barcode, and all editable positions within 2 nt of the variant in both members of a pair, so that the two alleles are scored on identical positions. Within a replicate, the retained site rates were averaged without weighting to give the insert’s replicate score, and the insert-level score is the arithmetic mean over available replicates. No background subtraction and no fitted sequence-context correction were applied.

Within each replicate, the allelic difference is the alternate-insert score minus the reference-insert score, and the reported effect (‘ALT − REF’) is the mean of those replicate-level differences; the log₂ allelic ratio is formed the same way, with replicates contributing only where both scores are non-zero. These are relative editing effects on the integrated construct, not fold changes in the endogenous ATAC-seq signal. Pairs measured in fewer than two replicates were estimated but not tested.

Allelic differences were tested with a variance-moderated *t*-test on the replicate-level differences^44^, with the prior variance modelled as additive natural cubic splines (four degrees of freedom each) in log pair depth, log pair-mean score and log editable-position count, giving a fitted prior of 70.2 degrees of freedom. The null calibration of this test, based on replicate-only contrasts that remove any shared allelic effect (genomic inflation factor 1.04 over 6,198 null contrasts, one Benjamini-Hochberg rejection).

The benchmark used liver caQTL effects from a published study of 138 donors^35^, joined on variant and peak. The published beta is a FastQTL slope of inverse-normal-transformed accessibility on alternate-allele dosage, in between-donor standard deviations per alternate allele; it is already alternate-oriented and was not flipped. Its units differ from an allelic editing difference, and the panel holds no published effect with |beta| below 0.745, so only directional agreement is assessed.

### In vitro transcription of cytosine base editor mRNA

The editor was TadACBE 6d-SpRY, transcribed from two constructs differing only in their 3′ untranslated region: p1220 (pT7-PE-IVT TadACBE 6d SpRY, no UTR)

The IVT template was generated by PCR from the sequence-verified plasmid with primers supplying a functional T7 promoter and a poly(A)₁₁₉ tail (PE_IVT_T7repair_F and PE_IVT_PolyA119_R_V2; sequences in Supplementary Table xxx). Reactions used NEBNext Ultra II Q5 Master Mix with 2 ng plasmid template in 50 µl, at an annealing temperature of 69 °C for 30 cycles. Products were checked on a gel, gel-purified, eluted in 20 µl nuclease-free water and quantified by NanoDrop.

In vitro Transcription was performed in 40 µl containing 0.5× T7 reaction buffer, 5 mM each of ATP, GTP, CTP and N1-methylpseudouridine-5′-triphosphate in place of UTP, 2 µg linear DNA template (50 ng/µl), 5 mM DTT, 4 µl T7 RNA polymerase mix, 4 mM CleanCap AG for co-transcriptional capping, 1 µl inorganic pyrophosphatase and 2 µl RNase inhibitor, incubated at 37 °C for 2 h. The template was then removed with 4 µl DNase I in a 100-µl reaction at 37 °C for 15 min.

mRNA was purified on APExBio RNA Clean magnetic beads at 1.8 volumes of beads per volume of DNase-treated reaction, with three 70% ethanol washes on the magnet, air-dried for 10 min and eluted in at least 30 µl RNase-free water. Purity was checked by NanoDrop and integrity and concentration on a High Sensitivity RNA TapeStation.

### Generation of HepG2-rs17248748 cell line

HepG2 TASOR-knockout cells (clone TKO8) were cultured in DMEM with 10% FBS and expanded for at least two days before nucleofection. Cells were washed with PBS, detached with trypsin for 10-15 min, counted, pelleted at 300 × g for 5 min, washed once in PBS and resuspended in supplemented SF Cell Line Nucleofector solution (16.4 µl solution plus 3.6 µl supplement per reaction) at 400,000 cells per 18 µl. For each reaction, 18 µl of cell suspension was combined with 2 µl of substrate — 500 ng of editor mRNA plus 50 pmol chemically synthesised sgRNA targeting rs17248748 (protospacer 5′-CAAAGCTCGACTCATTTTCT-3′) in a 20-µl Nucleocuvette strip, and nucleofected on a Lonza 4D-Nucleofector with program EH-100. A pmaxGFP plasmid reaction was included in every batch as a delivery control. After the pulse, cuvettes were left at room temperature for 10 min, cells resuspended in 80 µl pre-warmed medium, transferred to pre-equilibrated plates and returned to 37 °C, 5% CO₂. Genomic DNA was extracted from each nucleofected pool, the rs17248748 locus amplified, gel-purified and sequenced as whole amplicons on Oxford Nanopore (Quintara Biosciences). Reads were analysed with CRISPResso2 against the same reference.

### LDL uptake assay

Uptake was measured as a within-well competition between the edited pool and an unedited reference line HepG2 TASOR-KO rtTA-BFP, which is constitutively BFP-positive; the edited pools are BFP-negative. Cells were seeded in flat-bottom 96-well plates at 24,000 edited cells plus 24,000 BFP-positive reference cells per well in 150 µl medium, six wells per pool. The following day medium was replaced with 150 µl Opti-MEM I reduced-serum medium without phenol red for overnight serum starvation. On the day of the assay, medium was replaced with 50 µl Opti-MEM without phenol red containing pHrodo Red LDL from human plasma (Thermo Fisher L34356) at 1:400, and cells were incubated for 3 h. Cells were then washed with PBS, detached with 50 µl trypsin for 5 min, resuspended by pipetting, mixed with 50 µl FACS staining medium (Opti-MEM with 2% FBS and 2 mM EDTA) and analysed immediately. Flow cytometry was performed on a BD FACSymphony A1 with up to 20,000 events per well, wells acquired sequentially at approximately 1.5 min each, and no compensation applied.

### Variant Annotation

All 2,493 library variants were annotated with public functional genomic, population and trait data and with sequence-based predictions. No annotation was used in selecting the loci or variants or consulted while the screens ran; the comparison was made once, on the complete set, after the screens. Annotations are keyed by coordinate and alleles rather than rsID, some variants carrying a non-rs identifier or one that differs between releases for the same indel, and allelic effects are given throughout for the alternate allele. Each listed reference allele was checked against GRCh38; where it disagrees, by a reference/alternate swap or an indel anchored within a nearby repeat, all sequence-based predictions are reported as missing rather than scored in an unverified orientation.

### Measured chromatin in HepG2

ENCODE GRCh38 fold-change-over-control bigWigs were read by range request, one genomic span per cluster of variants, with uncovered bases treated as zero. Two HepG2 ATAC-seq experiments were used (ENCSR042AWH, ENCFF664EJT; ENCSR291GJU, ENCFF645OHB), summarised as the mean and maximum fold change within ±250 bp and the mean within ±50 bp, and HepG2 H3K27ac (ENCSR000AMO, ENCFF022TZG) the same way over ±500 bp; the ATAC ±250 bp mean and the H3K27ac ±500 bp mean are the two “active chromatin” annotations used below. Peak membership came from the IDR-thresholded calls of the same experiments (ENCODE4 pipeline v1.9.1; ENCFF438JMM, ENCFF609BSU), a variant counting as in a peak when its base falls inside a peak interval; this replaces an inherited peak column of unestablished provenance and is used only for the statement that the validated variant lies in a HepG2 ATAC peak (Fig. 3A), Fig. 2 using the continuous signal.

### Predicted allelic effects

AlphaGenome (API, SDK 2.x, model v2) was run with a 1-Mb input centred on each variant. For accessibility, DNase-seq tracks were predicted for both allelic sequences in HepG2 (EFO:0001187) and adult liver (UBERON:0002107), using each condition’s paired-end track, the protocol trained on observed data; each allele’s value is the mean predicted signal within ±250 bp at 1-bp resolution, and the allelic effect is the log₂ alternate-to-reference ratio with a pseudocount of 0.05, about the 90th percentile of per-base signal over a 1-Mb window, which keeps closed-chromatin noise from producing large ratios. For transcription, the same model was scored with the recommended scorers: CAGE through a 501-bp centre mask, giving the log₂ change in predicted initiation at the site, and RNA-seq through a gene mask, giving the predicted log fold change per gene in the window, from which the locus candidate gene was kept (the larger effect where a locus names several). Only observed tracks were used, averaged where several exist, non-coding genes excluded. ChromBPNet HepG2 predictions for both alleles were taken as supplied in the variant table and not recomputed.

### Trait association, allele frequency and cell-line genotype

LDL-C statistics come from the full GLGC multi-ancestry release (hg19), matched on chromosome, position and alleles in either orientation, with effect size, Z-score and frequency re-expressed for the alternate allele and signs inverted where the release assigns the alleles the other way round; the circulated per-locus extracts were not used, one window ending early and omitting screened variants.

Allele frequencies, including per-population values, are gnomAD v4.1 genome frequencies of the alternate allele, genomes because the library is almost entirely non-coding; a frequency also served by the portal was discarded for mixing exome and genome values. HepG2 genotypes come from ENCODE whole-genome sequencing of the line (ENCSR276ECO, ENCFF989GDN, GATK HaplotypeCaller, hg19), matched on position and alleles, with unrecorded sites called homozygous reference; the calls are polyploid, HepG2 being aneuploid, so ploidy, alternate copy number and the maximum editable fraction were recorded. They bound the achievable editing rate and establish which variants can be installed rather than reverted, and enter no effect direction.

### Allele-specific motif scan at the validated variant

The motif analysis for rs17248748 (Fig. 3D) used motifbreakR against 1,092 human position weight matrices (JASPAR2022 CORE and HOCOMOCO v11 CORE) on GRCh38, with the information-content method, a threshold of P < 1 × 10⁻⁴ and the package’s exact allele p-values, the reference base having been verified against GRCh38 first. HNF4A and HNF4G share a near-identical matrix, so the scan cannot distinguish them.

### Comparing annotations with the assays

Eight annotations enter the comparison (Fig. 2A): predicted allele-specific accessibility (AlphaGenome HepG2 and liver DNase; ChromBPNet HepG2), predicted allele-specific transcription (AlphaGenome CAGE; candidate-gene RNA), active chromatin irrespective of allele (HepG2 ATAC ±250 bp and H3K27ac ±500 bp) and trait association (GLGC LDL-C effect of the alternate allele). Thresholds and groupings were fixed before the annotations met the assay results and not adjusted afterwards.

Loci differ by orders of magnitude in variant count, linkage structure and baseline chromatin activity, so every annotation is compared within locus: variants with a value at a locus were rank-transformed to a rank-normal score, taking the magnitude of the predicted effect for the allelic models, the question being which variants are predicted to act rather than in which direction. Agreement with each assay is the odds ratio per standard deviation of that score — so that single annotations and group averages are comparable — in a binomial model of hit status with locus fixed effects, fitted among the variants that assay tested, dropping loci with no variation in outcome and reporting separated fits as unavailable (Fig. 2B, left).

Direction was assessed separately, among the hits of the paired assay and only where both quantities have a non-zero sign (Fig. 2B, right): the AlphaGenome HepG2 and liver DNase log₂ effects and the ChromBPNet alternate-minus-reference difference against the varACCESS editing difference, and the two predicted transcription effects against the MPRA allelic skew, each as a percentage of hits with a two-sided exact binomial test against 50% and a 95% confidence interval. The chromatin annotations have no allelic sign, CRISPRi silencing a region rather than an allele, so they are drawn as separate symbols and test a different quantity, not comparable with the rows above: among CRISPRi hits in the top quartile of that mark, whether the sign of the CRISPRi effect matches the direction expected from loss of the locus candidate gene, as recorded in the variant table.

### Scores, linkage groups and candidate annotation

Two per-variant scores combine within-locus rank-normal scores by Stouffer’s method over the inputs available for a variant, each clipped at zero so a weak input cannot cancel a strong one. The experimental score uses the strength of every assay that tested the variant — absolute adjusted Z for base editing, absolute Z for CRISPRi, and the significance of the MPRA and varACCESS effects, varACCESS by significance rather than by the size of its editing difference, which if large but imprecise would otherwise top its locus without being a hit. The computational score averages annotation scores within three groups (predicted allelic effect; active chromatin), clips each group average at zero and combines the groups the same way; under no signal it exceeds 1.645 in 5.0–7.3% of simulated draws for one to three groups, taken as an approximate one-sided 5% threshold for computational support.

Candidates are ranked within linkage groups rather than loci (Fig. 2D), a 1-Mb locus usually carrying several independent signals. A linkage group is a connected component of the graph joining each variant to the sentinel or sentinels it tags at r² ≥ 0.8 in any of the four ancestries in the variant table, pooled because the library was built on trans-ancestry linkage disequilibrium; a variant tagging no sentinel forms its own group, giving 221 groups over the 2,493 variants. The scores stay within-locus, most groups holding too few variants for a within-group rank.

In the candidate heatmap (Fig. 2E; full list in Supplementary Fig. S3) each annotation is paired with the assay measuring the same quantity — ATAC and H3K27ac with CRISPRi, the three accessibility models with varACCESS, the two transcription models with MPRA, the GLGC effect with base editing at an installable substitution — and the symbol states whether the two agree for that variant. These are per-variant rules, not statistics, independent of the models above. Where a direction exists, a cell agrees when predicted and measured signs match, graded strong or mild by whether the prediction reaches the 75th library percentile, so grading reflects the size of the prediction rather than the reliability of its sign. The chromatin rows have no direction and are graded by percentile alone (strong and mild agreement at or above the 90th and 75th, mild and strong disagreement below the 75th and 50th), a cross there meaning only that a CRISPRi-required element carries unremarkable HepG2 signal. Cells are blank wherever no comparison is defined: the paired assay did not call the variant, either quantity is zero, the annotation has no value, or the variant has no genome-wide significant association or no installable base-editing hit. A final column summarises the annotations independently as the mean of the same three group percentiles.

## Acknowledgement

The authors thank Grigoriy Losyev and the BWH flow cytometry core for flow cytometry support.

## Funding

Funding for this work was obtained from HG012010 (L.P., R.I.S.), HG012003 (.D.R., M.L., and K.M..), and HG012010 (X.L.).

## Contribution

Q.V.P. conducted base editing screening, CRISPRi screening, and rs17248748 follow up experiments. T.Y., J.Z., and J.R. processed and analyzed base editing and CRISPRi data. R.I.S. and J.D. processed and analyzed the varACCESS data. N.R. established the rs17248748 HepG2 cell line. E.L. and G.L. designed the 18 loci library. H.Z., E.v.B., and X.L. conducted statistical analysis and computational annotation of variants. K.G. and K.D. built the Lipid Knowledge Portal. J.D.R., M.L., and K.M. conducted, processed, and analyzed the MPRA experiments. Q.V.P. prepared the figures and wrote the manuscript with R.I.S. L.P. and R.I.S. supervised the project.

## Supplementary Figures

**Supplementary Fig. S1.**
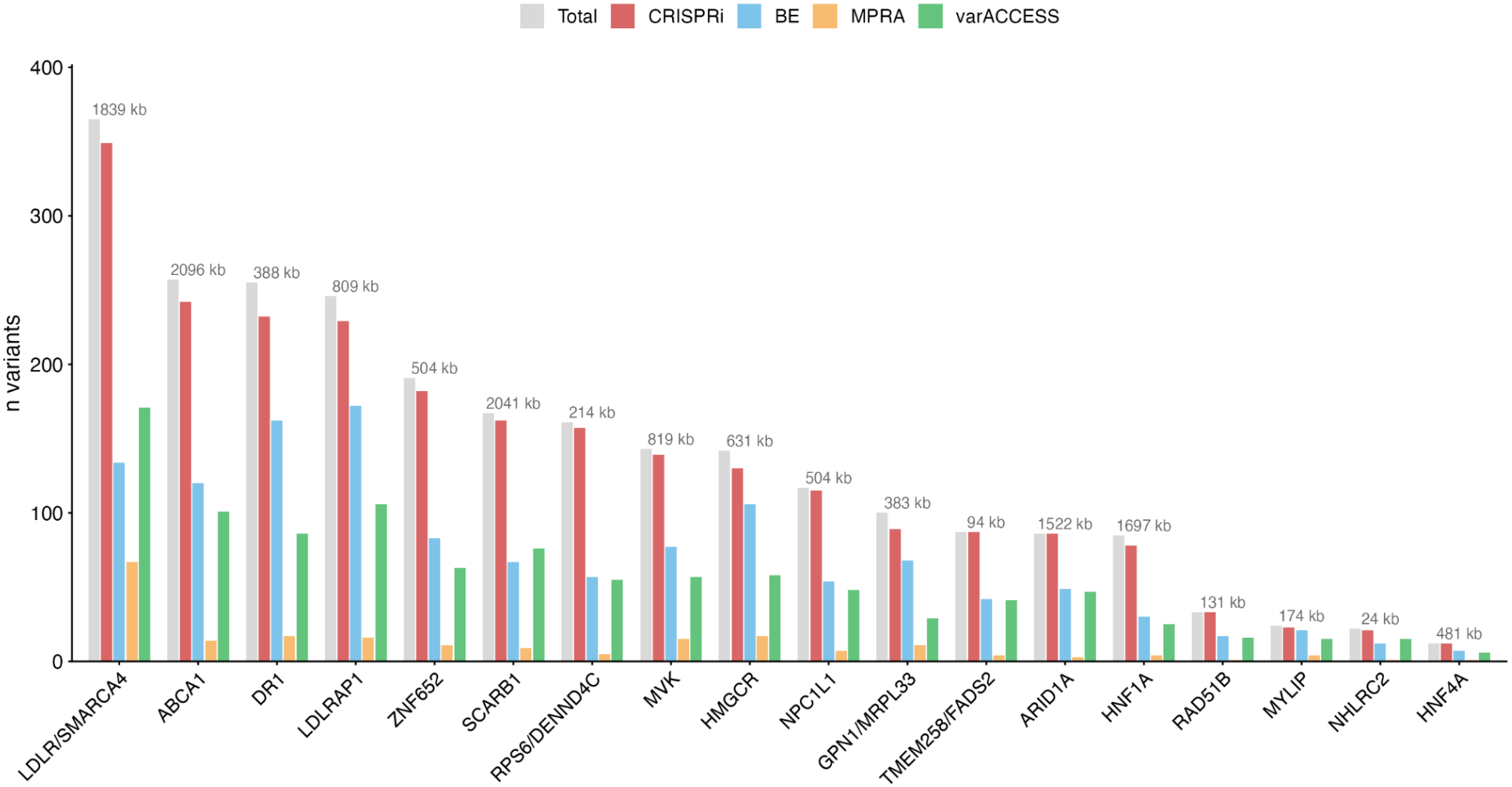
Overview of locus coverage. Grey bars give the number of variants screened at each locus and the coloured bars the number tested in each assay; loci are ordered by total. The label above each locus is the genomic span from its first to its last screened variant. Counts range from 12 variants at *HNF4A* to 365 at *LDLR*/*SMARCA4*, and spans from 24 kb at *NHLRC2* to 2,096 kb at *ABCA1*. Span is the distance between the outermost screened variants, not the 1-Mb (±500 kb) window the variants were selected from: every locus was drawn from a window of the same size, so a short span means the selected proxies happened to sit close together.

**Supplementary Fig. S2.**
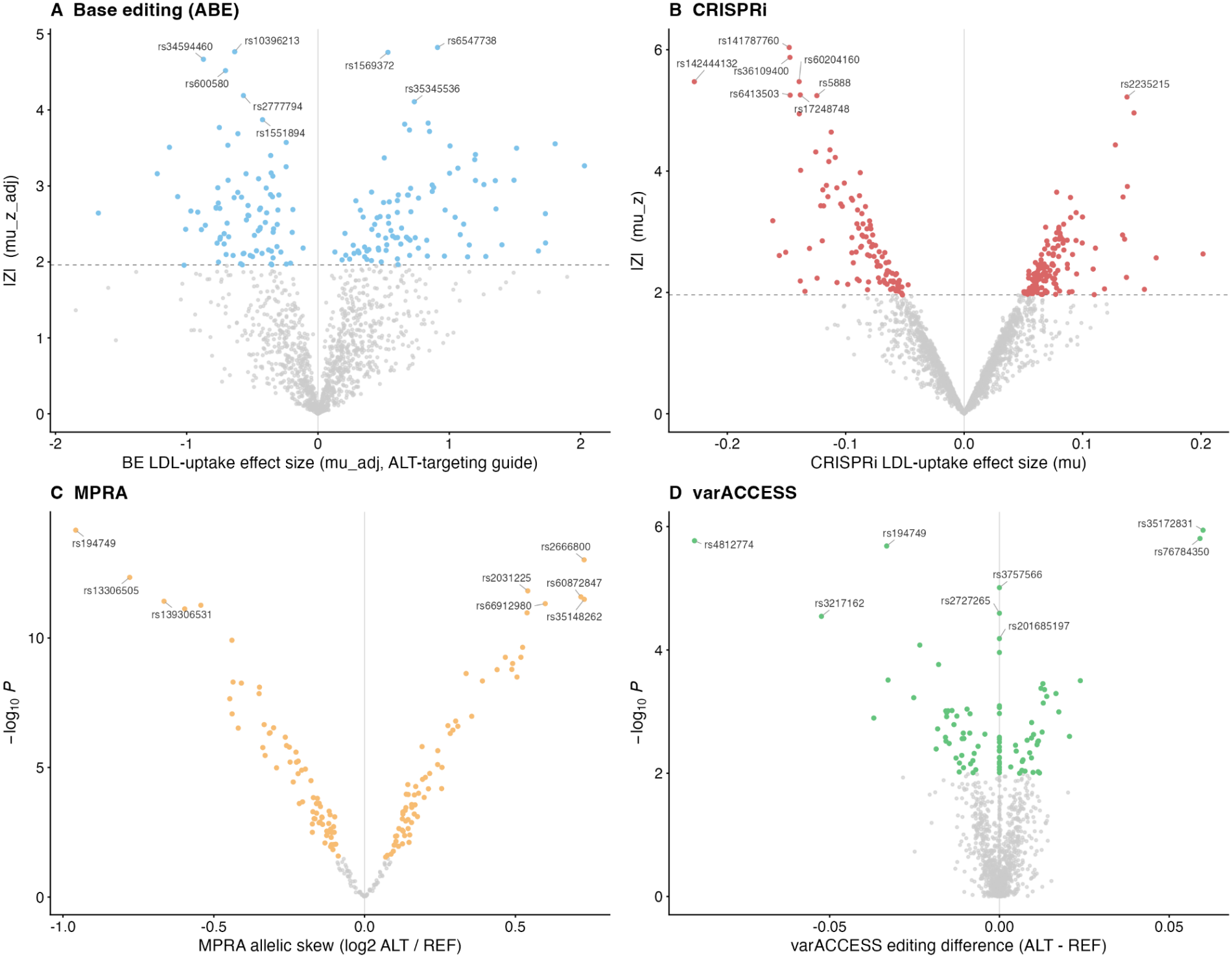
Effect against significance for each of the four assays. **(A)** Base editing (ABE). *x* is the LDL-uptake effect size of the ALT-targeting guide (‘mu_adj’, bystander-adjusted) and *y* the magnitude of its Z score (|’mu_z_adj’|). 1,278 variants tested, 178 called. The dashed line is the hit threshold, |Z| ≥ 1.96. **(B)** CRISPRi. *x* is the guide-pair LDL-uptake effect size (‘mu’) and *y* the magnitude of its Z score (|’mu_z’|); 2,366 variants tested, 243 called on the same |Z| ≥ 1.96 rule, marked by the dashed line. **(C)** MPRA. *x* is the allelic skew (log₂ ALT/REF) and *y* the unadjusted *P* from the limma fit, with hits called on adj. *P* < 0.05 (138 of 207). The 207 variants assayed were selected from the hits of the other three assays, so the hit rate here is a property of that selection, not an estimate of the assay’s hit rate on an unselected library. **(D)** varACCESS. *x* is the ALT − REF editing difference and *y* the unadjusted *P* of the editing-difference test, with hits called on Benjamini–Hochberg *q* < 0.05 (91 of 1,015). Twenty-one hits lie on *x* = 0, called significant at an editing difference of exactly zero; see the note on the varACCESS significance columns in the Methods.

**Supplementary Fig. S3.**
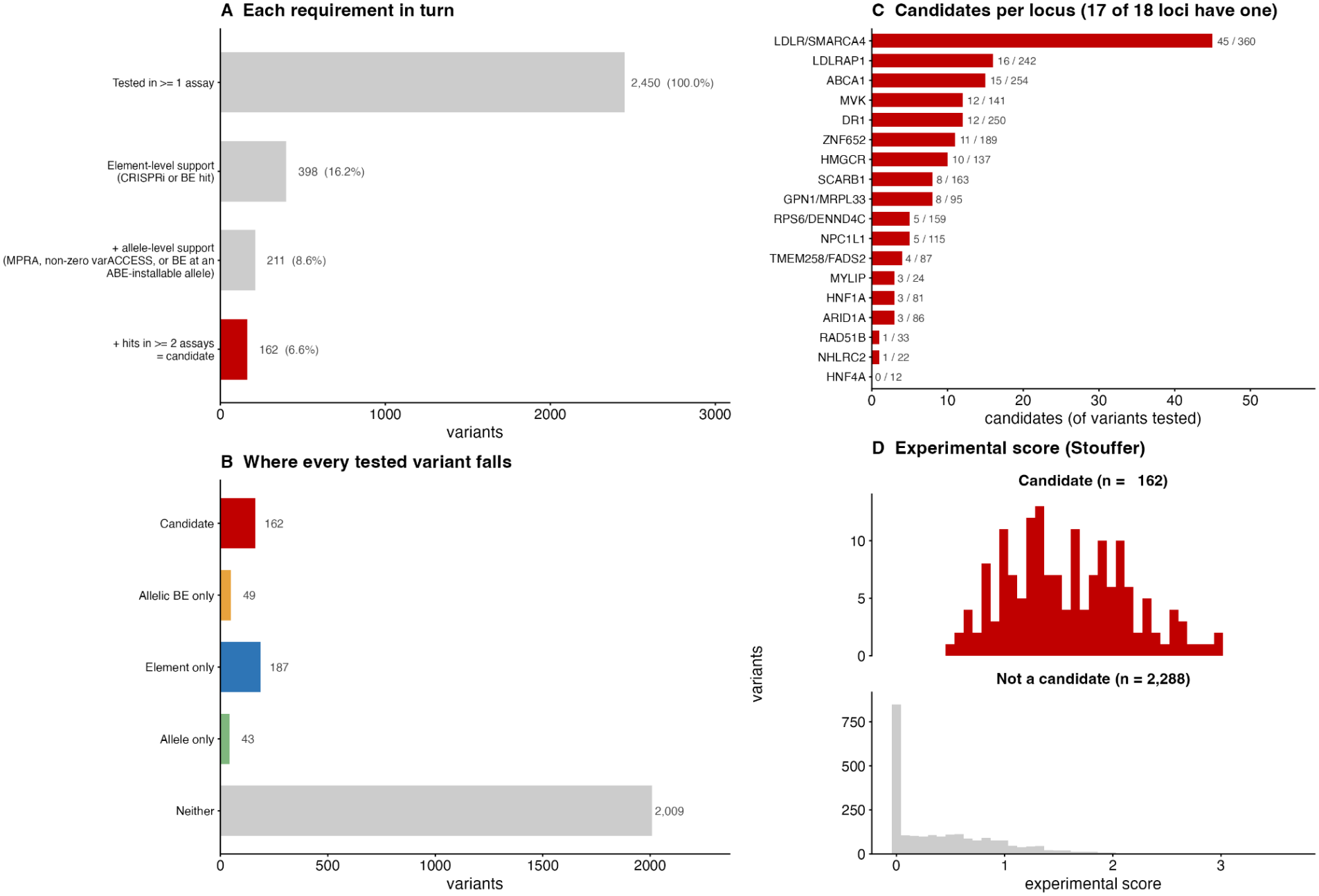
Experimental Scoring. **(A)** Each requirement of the candidate rule applied in turn, over the 2,450 variants tested in at least one assay. Element-level support is a CRISPRi or base-editing hit (398 variants, 16.2%). Allele-level support is an MPRA hit, a varACCESS hit with a non-zero ALT − REF editing difference, or a base-editing hit at a variant an ABE can install (211 variants retain both, 8.6%). Requiring hits in at least two assays leaves the 162 candidates (6.6%). **(B)** Every tested variant placed in one of the five rule classes. The 49 variants between the last two bars of A are the “Allelic BE only” class: a base-editing hit at an installable allele satisfies both kinds of support on its own, but is a single assay, so it does not reach the two-assay requirement. **(C)** Candidates per locus, with the number of variants tested at that locus beside each bar. Seventeen of the 18 loci have at least one. *HNF4A*, the smallest locus with 12 variants tested, has none. *LDLR*/*SMARCA4* has 45, more than a quarter of the whole set, in line with its 360 tested variants. **(D)** The experimental score that ranks the candidates: the within-locus rank-normal z of each assay’s signal strength, clipped at zero and combined across assays by Stouffer’s method. Candidates and the remaining tested variants are drawn on separate axes because 162 would be invisible beside 2,288.

**Supplementary Fig. S4.**
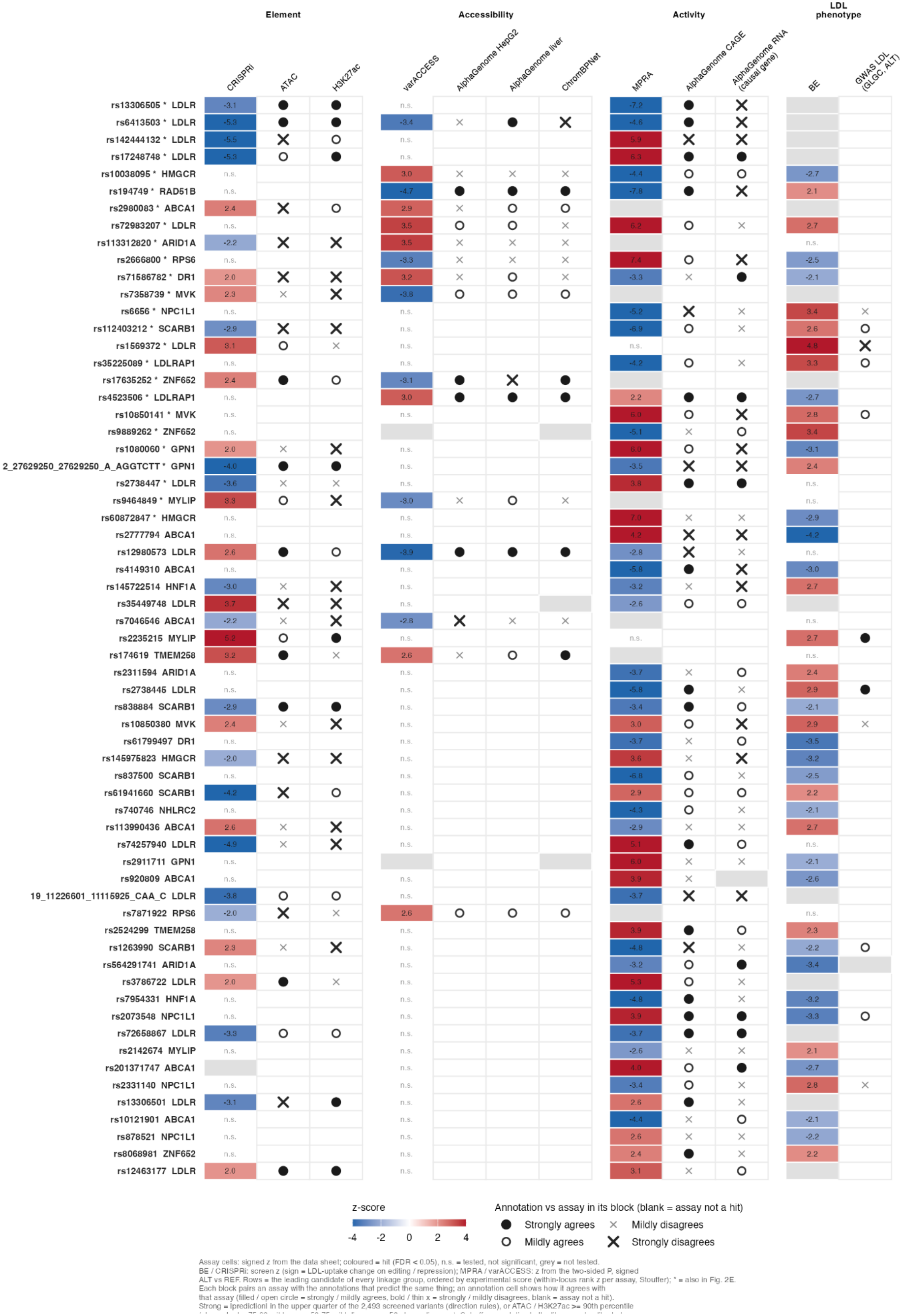
All 63 linkage-group leaders with their annotations. The full version of Fig. 2E, which shows only the 25 highest-scoring rows. Each row is the leading candidate of one linkage group — the highest experimental score in that group — ordered by that score, with the locus beside the rsID. An asterisk marks the 25 rows that appear in Fig. 2E. Assay cells give the signed z from the data sheet, coloured where the assay called a hit, “n.s.” where the variant was tested without reaching significance and grey where it was not tested. Each block pairs an assay with the annotations that predict the same quantity, and every annotation cell shows whether it agrees with that assay: filled or open circle for strong or mild agreement, bold or thin cross for strong or mild disagreement, blank where the assay is not a hit and there is nothing to agree with. The thresholds, and the library-wide concordance of each annotation–assay pair, are in the note beneath the figure.

**Supplementary Fig. S5.**
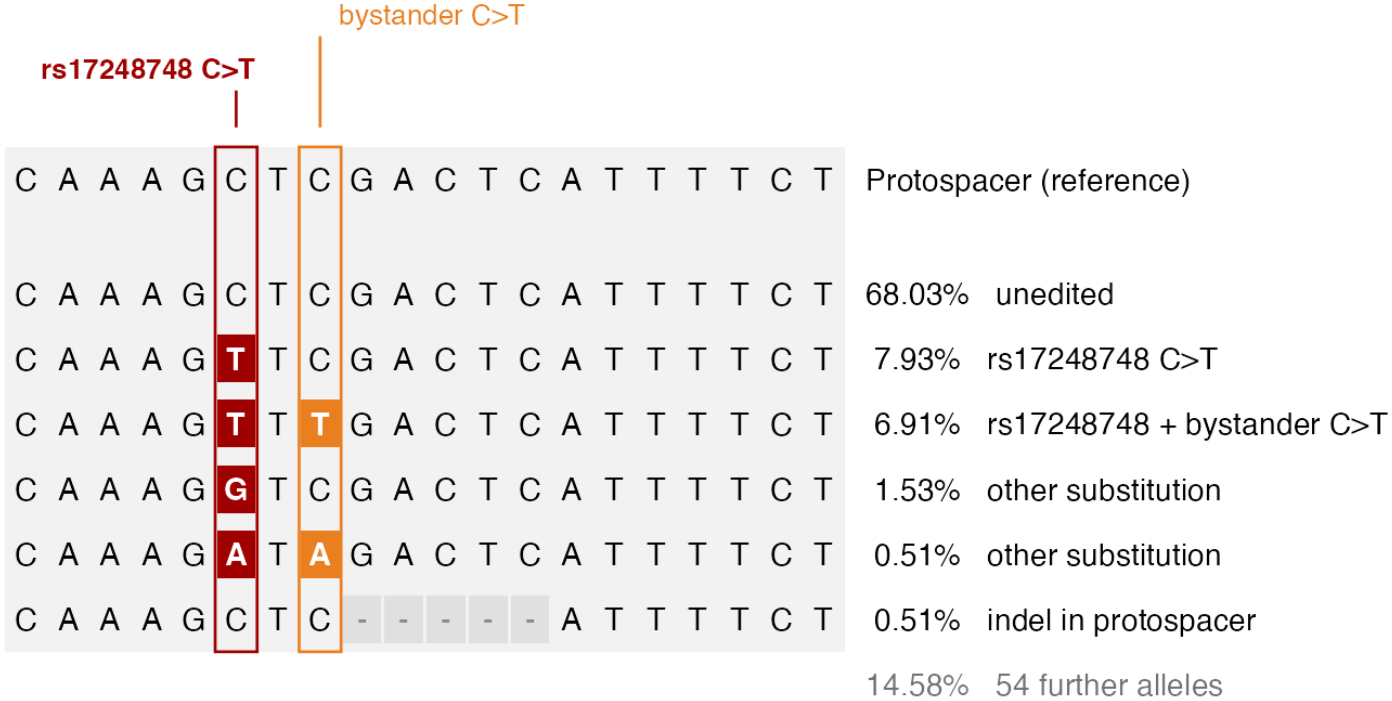
Base-editing outcomes at rs17248748 in the edited cell pool. Each row is one allele of the 20-nt protospacer, ordered by frequency, with the reference protospacer on top and the percentage of reads carrying that allele beside it. Edited bases are boxed and coloured: the rs17248748 cytosine at protospacer position 6 and the bystander cytosine at position 8 (chr19:11,095,366). Deletions are shown as dashes, insertions as lower case. Rows are whole molecules and are mutually exclusive, so the percentages sum to 100% of the 391 reads; the six most frequent alleles are drawn and the remainder pooled in the last line. 266 reads (68.0%) are unedited, matching CRISPResso2’s own unmodified count.

**Supplementary Fig. S6.**
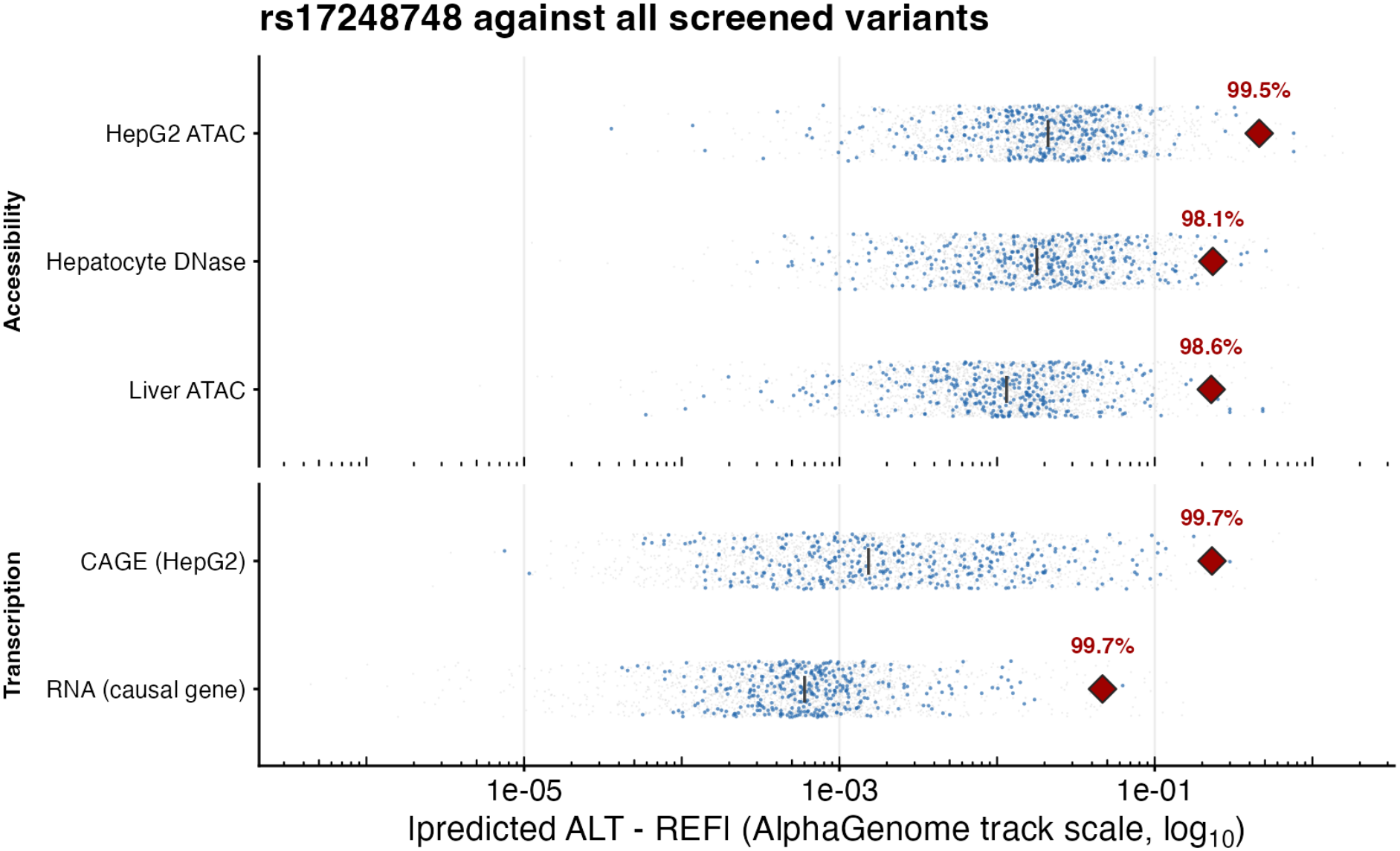
rs17248748’s AlphaGenome predictions among all screened variants. Each row is one AlphaGenome track; *x* is the absolute predicted difference between the alternate and reference allele, on AlphaGenome’s own track scale and a log10 axis. Grey points are all 2,493 screened variants, blue the variants of the LDLR/SMARCA4 locus, the vertical tick the median of all screened variants, and the red diamond rs17248748, labelled with its percentile within the locus. Accessibility tracks are the center-masked log2 change in predicted HepG2 ATAC, hepatocyte DNase and liver ATAC signal. Transcription tracks are the predicted CAGE change in HepG2 over ±250 bp around the variant, and the predicted RNA-seq log fold change over the exons of the locus causal gene.

## Notes

### Competing Interest Statement

The authors have declared no competing interest.

